# The EBI2/CH25H Axis Regulates Mast Cell Progenitor Recruitment to Inflamed Pulmonary Tissue

**DOI:** 10.64898/2026.12.01.770545

**Authors:** Hadas Pahima, Camden A. New, Rizza U. Santos, Kenshiro Matsuda, Alexander Perniss, Radomir Kratchmarov, Tim Willinger, Nora A. Barrett, Daniel F. Dwyer

## Abstract

Mast cells (MCs) are evolutionarily ancient immune effector cells that dynamically expand within the lung during type 2 inflammation (T2I). MCs arise from rare circulating progenitors (MCps), however the mechanisms regulating MCp recruitment to the inflamed lung remain poorly understood. Here, we conduct cross-species single-cell transcriptomic analysis, identifying Epstein-Barr virus-induced gene 2 (EBI2) as a conserved MCp chemotactic receptor and showing shared endothelial expression of cholesterol 25-hydroxylase (CH25H), an enzyme required for generating the high-affinity EBI2 ligand 7α,25-dihydroxycholesterol (7α,25-DHC). Human MCps migrated towards 7α,25-DHC *in vitro*, while mice lacking either EBI2 or CH25H exhibited selective abrogation of murine MCp recruitment and maturation during T2I. Adoptively transferred wild type (WT) MCps were successfully recruited to the lungs of EBI2-deficient mice and underwent maturation, demonstrating a cell-intrinsic requirement for EBI2 in MCp recruitment. Together, these findings identify a central role for the EBI2/CH25H axis in MCp trafficking to the lung during T2I.

## Introduction

Mast cells (MCs) are tissue-resident immune cells that play a central role in the pathophysiology of type 2 inflammatory diseases (T2I), where their expansion at sites of mucosal inflammation represents a hallmark feature of disease progression^1–4^. MCs arise from rare circulating MC progenitors (MCps) that must be recruited to peripheral tissues before they can undergo maturation, suggesting therapeutic potential in blocking MCp recruitment from the bloodstream to sites of inflammation. In C57/B6 mice, both MCps and mucosal MCs (MMCs) can be recognized by high expression of β7 integrin (β7^high^), with MMCs additionally expressing aE integrin (ItgαE) and murine MC protease (mMCP)-1^5^. While the role of integrins in regulating MC recruitment to the periphery has been well established^6,7^, the chemotactic signals responsible for their recruitment remain elusive. Although MCp trafficking to the lungs is significantly reduced in mice lacking either CCR2 or CXCR2, in both cases receptor expression by tissue stromal cells rather than MCps themselves was found to be the critical factor.^8,9^

The G protein-coupled receptor (GPCR) Epstein-Barr virus-induced gene 2 (EBI2), encoded by *Gpr183*, is involved in the recruitment and activation of a wide range of immune cells during homeostasis and inflammation^10–13^. The most potent ligand for EBI2 is 7α,25-dihydroxycholesterol (7α,25-DHC)^14,15^, generated from cholesterol by the enzymes cholesterol 25-hydroxylase (CH25H) and cytochrome P450 7B1 (CYP7B1)^10,16^. Within the lung, EBI2 plays important roles in directing monocyte recruitment to fibroblast niches where they subsequently mature into macrophages^17^ and in mediating eosinophil recruitment during tuberculosis infection^18^.

Here, we report a central role for EBI2 in directing MCp recruitment to the lung during T2I. Comparative single-cell RNA sequencing (scRNA-seq) analysis of mouse and human MCps identified EBI2 as one of the few chemotactic receptors conserved across species, while CH25H was significantly upregulated by venous endothelium during T2I in both species. Human MCps expressed cell surface EBI2 and migrated towards 7α,25-DHC in an EBI2-dependent manner, while murine MCp recruitment to the lung *in vivo* and downstream MCp maturation were selectively abrogated in mice lacking either the CH25H enzyme or the EBI2 receptor. Adoptively transfered WT MCps were recruited to the lungs of mice lacking EBI2 in hematopoietic cells and subsequently upregulated the MMC maturation marker ItgαE, identifying the axis as both necessary and sufficient for mediating MCp migration to inflamed airways. Thus, our findings establish a vital role for the EBI2/CH25H axis in mediating MC expansion during T2I, identifying a critical chemotactic axis responsible for mediating MCp trafficking to the lung.

## Results

### MCps rapidly accumulate and are maintained in the inflamed lung

To understand the dynamics of airway MC expansion during T2I, mice were sensitized and challenged with *Dermatophagoides pteronyssinus* extract (DerP)^19^, after which leukocyte expansion was evaluated at 24h, 72h, and 120h after the final challenge (Figure 1A). Immediately prior to sacrifice, mice were injected intravenously (i.v.) with FITC-labeled anti-CD45 antibody to differentiate circulating (FITC^+^) from parenchymal (FITC^-^) leukocytes (Figure 1A)^20^. In saline-challenged mice, CD45^+^ cells within the lung primarily localized to the vasculature (Figure S1A). DerP challenge elicited robust recruitment of leukocytes to the lung parenchyma at 24h, which significantly declined by 72h and decreased further at 120h (Figure 1B, S1A). Next, we conducted a focused analysis of β7^high^ MCs (Lin^-^FCεRI^+^CD117^+^Itgβ7^high^), eosinophils (CD45^+^Lin^-^SiglecF^+^SSC^high^FSC^low^) and basophils (Lin^-^SiglecF^-^Ly6G^-^ CD45^low^CD49b^+^) (Figure S1B-C). All three granulocyte populations exclusively localized to the vasculature in saline-challenged mice (Figure 1C, S1D-E). Within 24h following the final challenge, β7^high^ MCs were predominantly parenchymal, indicating recruitment of circulating progenitors, and their abundance significantly increased within the lung at 24h and 72h. Interestingly, the frequency of vascular β7^high^ MCs was also significantly increased at 24h following DerP challenge relative to saline-challenged mice, but declined by 72h, suggesting an increase in circulating MCps in response to ongoing T2I (Figure 1C). Eosinophil recruitment to the lung parenchyma was robustly observed at 24h and remained high through 120h, while basophils exhibited only modest recruitment at 24h and were largely absent by 72h (Figure S1D-E). In contrast to β7^high^ MCs, no significant differences were observed in the number of intravascular eosinophils and basophils relative to saline-challenged mice at any timepoint (Figure S1D-E).

**Figure 1:**
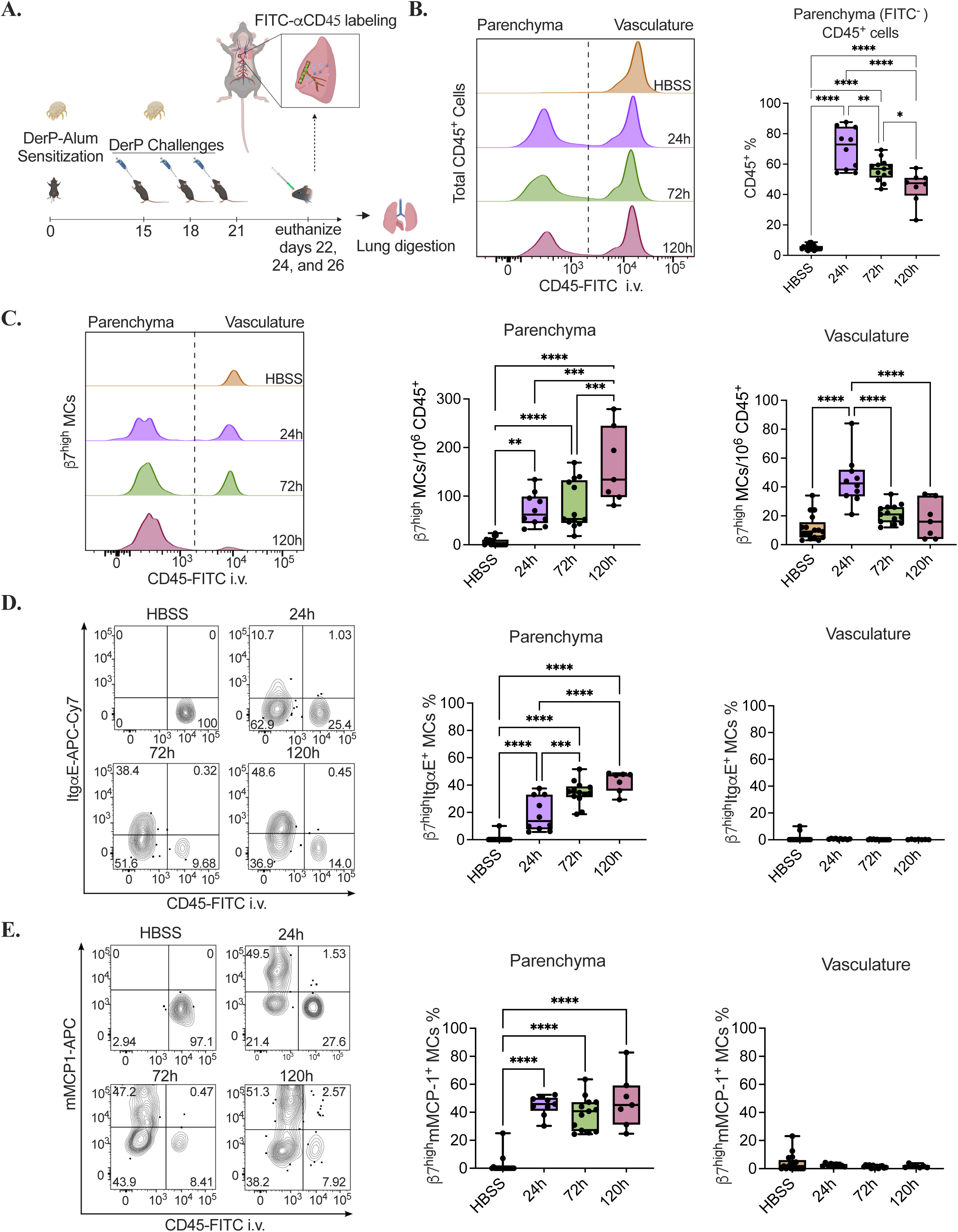
**(A)** Schematic protocol for generating HDM-induced T2I and administration of FITC-αCD45 antibody for i.v. labeling. **(B)** Representative histogram showing CD45^+^ localization within the lung (left) and quantitative analysis (right) showing parenchymal CD45^+^ cell percentages in control mice and at 24h, 72h and 120h after the last challenge. (Tukey’s Multiple Comparisons test). **(C)** Representative histogram showing β7^high^ MCs localization within the lung (left) and quantitative analysis showing parenchymal (middle) and vascular (right) β7^high^ MCs per 10^6^ CD45^+^ cells within each compartment in control mice and at 24h, 72h and 120h after the last challenge. (**D-E**) Representative contour plots showing expression of ItgαE **(D)** and mMCP-1 **(E)** in control mice and at 24h, 72h and 120h after the last challenge (left) and quantitative analysis showing ItgαE and mMCP-1 expression by parenchymal β7^high^ MCs (middle) and vascular β7^high^ MCs (right) as a percentage of total MCs in control mice and at 24h, 72h and 120h after the last challenge (n=7-17 mice per group from 3-4 experiments, Tukey’s Multiple Comparisons test).

Mature MMCs are marked by expression of ItgαE^+^ and mMCP-1^5^. Consistent with their characterization as MCps, vascular β7^high^ MCs did not express either marker at appreciable levels. Within the parenchyma, ItgαE expression was low at 24h but increased steadily over time, with nearly half of parenchymal β7^high^ MCs expressing ItgαE at 120h. In contrast, intracellular mMCP-1 was more rapidly induced, reaching peak expression at 24h (Figure 1D-E). Thus, β7^high^ MC expansion within the airways displayed unique dynamics relative to other granulocytes, with both recruitment and maturation continuing to increase over time following the final challenge.

### Cross-species transcriptomics analysis identifies EBI2 as a conserved MCp receptor

We next sought to identify the signals responsible for directing MCp recruitment to the lung during T2I. As MCs are highly conserved between human and mouse^21,22^, we conducted a cross-species scRNA-seq analysis to identify common receptors expressed by MCps. For human, we constructed a merged dataset combining two previously published datasets focused on circulating MCps and CD34^+^ progenitor cells (Figure S2A-B).^23,24^ A sub-analysis of all human progenitor populations with detectable *CD34* expression (Figure S2A-B) resulted in 5 clusters, identified as MCps (*MS4A2, HDC, FCER1A, KIT, MITF*), erythrocytes (Ery) (*EPOR, KLF1, CA1, HBB*), multipotent progenitors (MPP) (*PCDH9, CRHBP, AVP, SPINK2*), neutrophil progenitors (Neu) (*ELANE, MPO, PRTN3*, *AZU1*) and lymphocyte progenitors (Ly) (*JCHAIN, LTB, NKG7, KLRB1*) (Figure 2A-B, Data S1). In mice, scRNA-seq was conducted on flow-sorted splenic CD117⁺CD16/32⁺ cells, a population previously identified as enriched for MCps^25^ (Figure S2C). Clusters enriched for *Kit*, encoding CD117, were then computationally isolated and re-clustered, excluding clusters exhibiting high expression of the dendritic cell marker *Itgax*. (Figure 2A and S2D). Differential gene expression analysis then identified clusters enriched for canonical markers of granulocyte-monocyte progenitors (GMPs) (*Mpo, F13a1, Ly6c2 and Ly86*)^26,27^, megakaryocyte-erythrocyte progenitors (MEPs) (*Gata1*, *Epor, Klf1 and Pf4*)^26,27^, eosinophil progenitors (EoPs) (*Prg2*, *Epx*), basophil progenitors (BaPs) (*Prss34, Cebpa, Hdc, Ms4a2, Fcer1a*), and MCs (*Kit*, *Mitf, Hdc, Ms4a2, Fcer1a*) (Figure 2A-B, Data S1). *Mcpt8* expression was observed in both the basophil cluster and the MC cluster, consistent with an MCp phenotype.^28^

**Figure 2:**
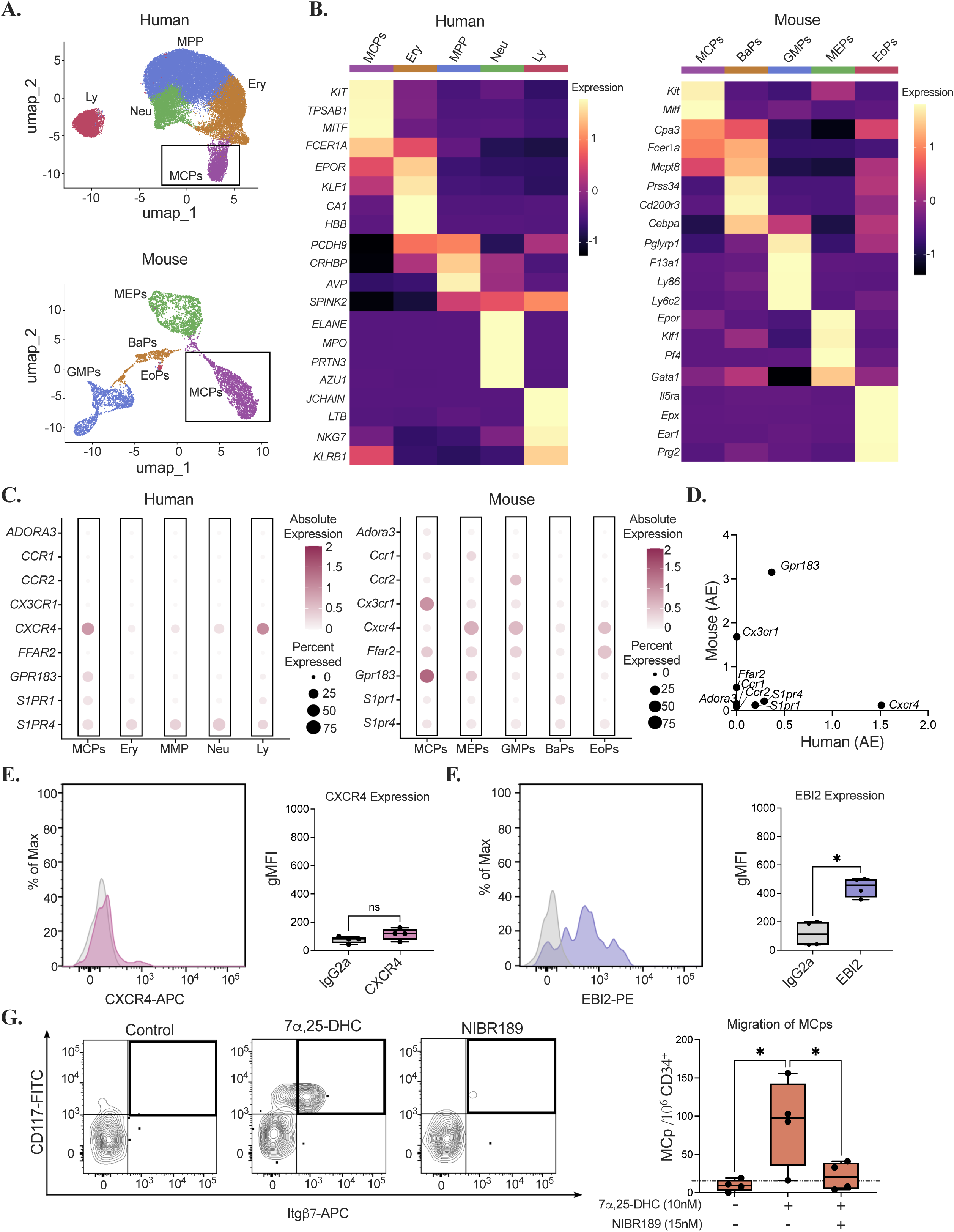
**(A)** Uniform Manifold Approximation and Projection (UMAP) plot showing circulating human CD34^+^ progenitor populations (top) and murine splenic CD117^+^CD16/32^+^ progenitor populations (bottom). **(B)** Row-normalized heatmap showing cluster-averaged differentially expressed population-defining genes in human (left) and murine (right) progenitor populations. **(C)** Dot plot analysis displaying normalized absolute expression of chemotactic receptor-encoding transcripts in human (left) and mouse (right) MCp clusters. **(D)** Comparative analysis showing absolute expression (AE) of chemotactic receptor-encoding transcripts in human (X axis) and mouse (Y axis) MCps. **(E-F)** Representative analysis (left) and Geometric Mean Fluorescence Intensity (gMFI) expression levels (right) of **(E)** CXCR4 (pink) and **(F)** EBI2 (purple) vs Isotype control (gray) on circulating CD34^+^CD117^+^FCERI^+^β7^high^ human MCps of four independent donors. (Paired t test). **(G)** Representative plots showing chemotaxis of human peripheral blood MCps (CD117^+^Itgβ7^high^) in a transwell assay under the following conditions: Vehicle, 10nM 7α,25-DHC and 10nM 7α,25-DHC + 15nM NIBR189 (left) and quantitative analysis of four independent donors (right). (one-way ANOVA test).

Mouse MCps expressed a surprisingly small repertoire of chemokine receptor-encoding transcripts, exhibiting robust *Cx3cr1* expression and low-level expression of *Ccr1*, *Ccr2*, and *Cxcr4*. An expanded analysis of chemotactic GPCRs^14,29–32^ further identified high expression of *Gpr183* (encoding EBI2); moderate expression of the *Ffar2* (encoding free fatty acid receptor 2); and low expression of *Adora3* (encoding adenosine A3 receptor), *S1pr1,* and *S1pr4* (encoding sphingosine 1-phosphate receptors 1 and 4, respectively) (Figure 2C). Human MCps exhibited an even more restricted repertoire of chemotactic receptor expression, with robust expression of *GPR183* and *CXCR4* and moderate expression of *S1PR1* and *S1PR4* but no detectable expression of the murine MCp-associated receptors *ADORA3*, *CCR1*, *CCR2*, *CX3CR1* or *FFAR2* (Figure 2C). Thus, MCps in both species expressed a limited repertoire of chemotactic receptors, of which only *GPR183* was highly expressed in both mouse and human (Figure 2D).

We next evaluated cell surface expression of CXCR4 and EBI2 on human MCps via flow cytometry. While *CXCR4* transcript was robustly expressed, no difference in cell surface protein expression was observed relative to the isotype control. In contrast, EBI2 was consistently detected and significantly elevated relative to isotype (Figure 2E-F). We next assessed whether EBI2 was biologically active on human MCps, observing significant migration in response to 7α,25-DHC, the principal ligand for EBI2^14^, relative to vehicle. This migration was abolished by pre-treatment with NIBR189 (15nM), a highly selective small molecule inhibitor of EBI2^33^ (Figure 2G). Collectively, these findings identified EBI2 as a candidate conserved regulator of MCp recruitment to peripheral tissues.

### Conserved endothelial expression of CH25H in airway T2I

The enzyme CH25H catalyzes the conversion of cholesterol to 25-hydroxycholesterol, which is subsequently hydroxylated at the 7α position by CYP7B1 to generate 7α,25-DHC^10^. To identify potential cellular sources of 7α,25-DHC in human, we first evaluated *CH25H* transcript expression in a recently published scRNA-seq dataset analyzing nasal mucosa^34^ from healthy control donors, chronic rhinosinusitis (CRS) patients without nasal polyps (CRSsNP), and both eosinophilic and non-eosinophilic CRS with nasal polyps (eCRSwNP and neCRSwNP, respectively)^34^ (Figure S3A, Data S1). *CH25H* expression was primarily detected in stromal cells, including basal epithelial cells, fibroblasts, and endothelial cells (ECs). Of these, fibroblast expression was primarily associated with CRSsNP and neCRSwNP, while ECs and basal epithelial cells exhibited the highest expression in T2I-associated eCRSwNP (Figure S3B). As endothelial expression was strongly associated with T2I, we next re-clustered the endothelial population to examine the expression of chemotactic factors across endothelial subsets. This analysis yielded four different subsets identified as sinonasal venous ECs (SV), lymphatic ECs (LECs), general capillary ECs (gCap) and arterial ECs (SA)^34,35^ (Figure 3A-B, Data S1). An analysis of chemokines and key enzymes revealed that *CH25H* and *CYP7B1* expression was primarily detected in *ACKR1*^+^ SV, and *CH25H* was elevated in SV from eCRSwNP patients relative to control CRSsNP donors (****p-adj < 0.0001) (Figure 3C, Figure S3C).

**Figure 3:**
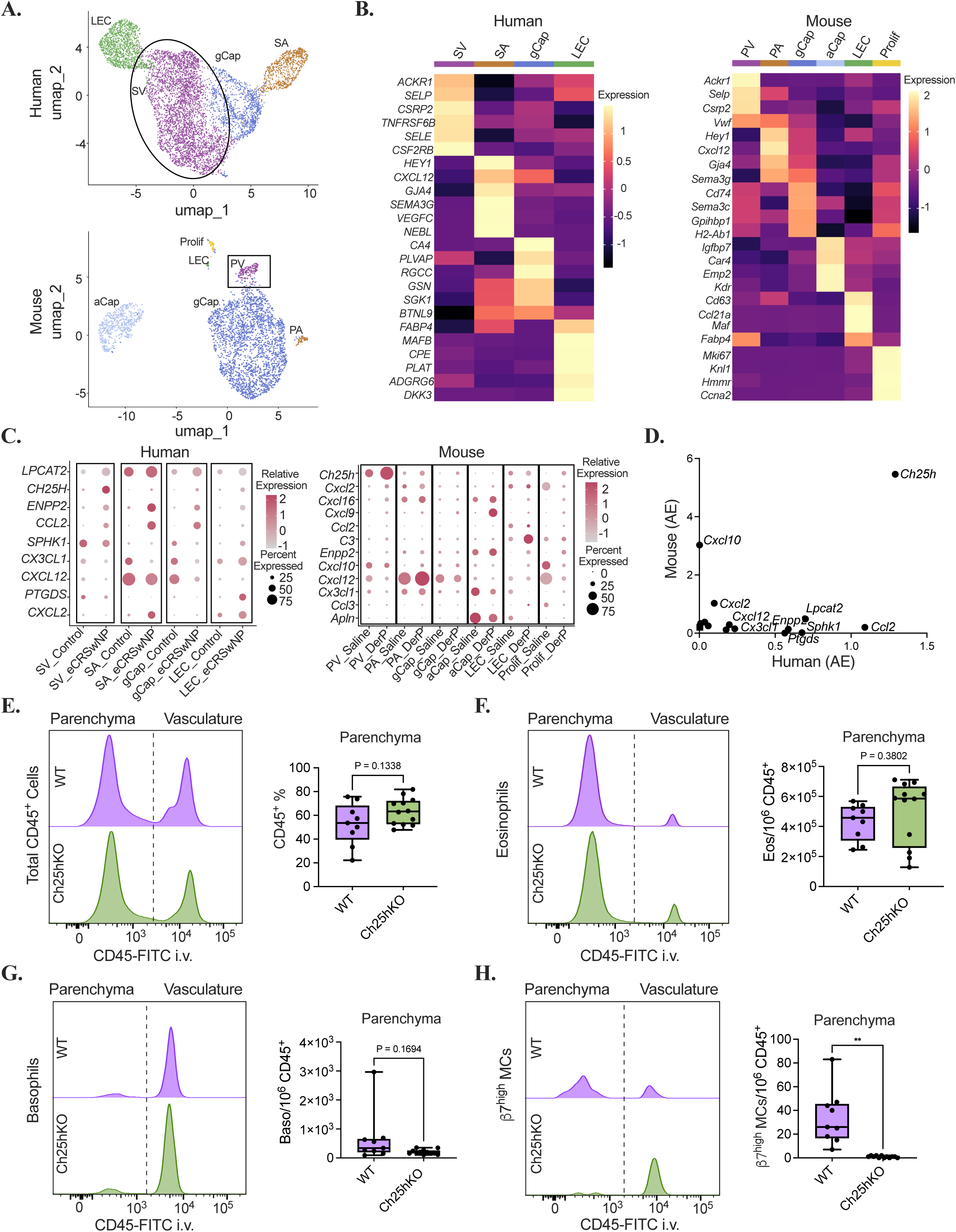
**(A)** UMAP of human sinonasal endothelial cells from healthy and diseased donors (Top) and murine lung endothelial cells from HBSS and HDM-challenged mice (Bottom). **(B)** Row-normalized, cluster-averaged heatmap showing relative expression of chemotactic receptor-encoding transcripts in human sinonasal EC clusters (left) and murine pulmonary EC clusters (right). **(C)** Dot plot analysis displaying normalized, relative expression of chemotactic factors and enzymes expressed in Human (left) and mouse (right) EC clusters. **(D)** Comparative analysis showing absolute expression (AE) of chemotactic factors-encoding transcripts in human (X axis) and mouse (Y axis) ECs. **(E)** Representative histogram showing localization of CD45^+^ leukocytes (left) and quantitative analysis of parenchymal localization (right) in WT (n=9) and Ch25hKO mice (n=12). (Welch’s t-test). **(F-H)** Representative histogram of **(F)** eosinophils **(G)** basophils and **(H)** β7^high^ MCs localization within the lung and quantitative analysis of each population as a percentage of CD45^+^ cells within each compartment in WT (n=9) and Ch25hKO mice (n=12). (n= 9-12 from 4 independent experiments, Welch’s t-test).

To complement this human dataset, we isolated mouse CD45^-^CD31^+^ ECs and CD45^-^CD326^+^ epithelial cells from the lungs of control and challenged mice for scRNA-seq analysis (Figure S3D). Clusters in which *Pecam1* or *Epcam* were expressed (encoding CD31 and CD326, respectively) were then computationally isolated and re-clustered (Figure S3E). Among the epithelial cells, we identified AT1, AT2, ciliated, secretory and proliferating cells, none of which had substantial expression of *Ch25h* (Figure S3F-G, Data S1), consistent with observations that human epithelial CH25H expression was primarily observed in basal EpC, known to be rare in the mouse lung^36^. After re-clustering ECs, we identified six populations corresponding to general capillary cells (gCap), aerocytes (aCap), pulmonary venules (PV), pulmonary arterioles (PA), lymphatic ECs (LEC) and proliferating ECs based on transcript expression patterns^35^ (Figure 3A-B, Data S1). As with humans, *Ch25h* and *Cyp7b1* expression was primarily associated with *Ackr1*^+^ venous ECs (Figure 3C and Figure S3H), a population previously shown to play a central role in leukocyte recruitment to peripheral tissue during inflammation^37^. While no T2I-associated differences were found in the expression of *Cyp7b1*, *Ch25h* was elevated in PV from DerP-challenged mice relative to the control group (****p-value < 0.0001) (Figure 3C). Further analysis indicated that *CH25H* was the most highly expressed gene associated with leukocyte trafficking during T2I in both species (Figure 3D), suggesting the conserved potential for ECs to directly mediate MCp recruitment to airway tissue via 7α,25-DHC production.

### MCp recruitment depends on EBI2/CH25H signaling

To test whether the EBI2/CH25H axis was involved in *in vivo* MCp recruitment to the lung during T2I, WT and Ch25hKO mice were sensitized and challenged with DerP and leukocyte recruitment was analyzed at 24h post-challenge. No differences were observed between the two groups in total CD45^+^ cell recruitment (Figure 3E) or the recruitment of eosinophils and basophils to the lung (Figure 3F-G). However, recruitment of β7^high^ MCs into the lung parenchyma was nearly completely abolished in the Ch25hKO mice, indicating a central role for this enzyme in mediating MC recruitment to the lung (Figure 3H). Importantly, there was not a similar decrease in β7^high^ MC concentration within the vasculature (Figure S4A), indicating that Ch25hKO mice did not exhibit any impairments in the circulating MCp pool. Together, these findings implicated CH25H as a central and selective regulator of MCp recruitment to the lower airways during T2I.

As prior studies have identified both cell-intrinsic and cell-extrinsic roles for CH25H during inflammation^38,39^, we next assessed whether the defect in MCp recruitment in Ch25hKO mice was mediated by EBI2. A prior report indicated CPA3-driven cre recombinase activity did not effectively delete cell-surface proteins from splenic MCps^40^. Thus, EBI2^fl/fl^ mice were crossed to Vav1^cre^ mice to generate mice in which EBI2 was selectively deleted in hematopoietic cells (Vav1^cre^EBI2^fl/fl^). Vav1^cre^EBI2^fl/fl^ mice and Vav1^WT^EBI2^fl/fl^ littermate controls were then sensitized and challenged with DerP. As with Ch25hKO mice, CD45^+^ cell recruitment remained comparable between the two groups (Figure 4A). Mirroring observations in Ch25hKO mice, β7^high^ MC recruitment into the lung parenchyma was again abolished in Vav1^cre^EBI2^fl/fl^ mice (Figure 4B). In contrast to Ch25hKO mice, β7^high^ MC numbers within the vasculature were significantly elevated in Vav1^cre^EBI2^fl/fl^ mice (Figure S4B). Thus, our observations specifically implicated the EBI2/CH25H axis in mediating MCp recruitment to the lung during T2I.

**Figure 4:**
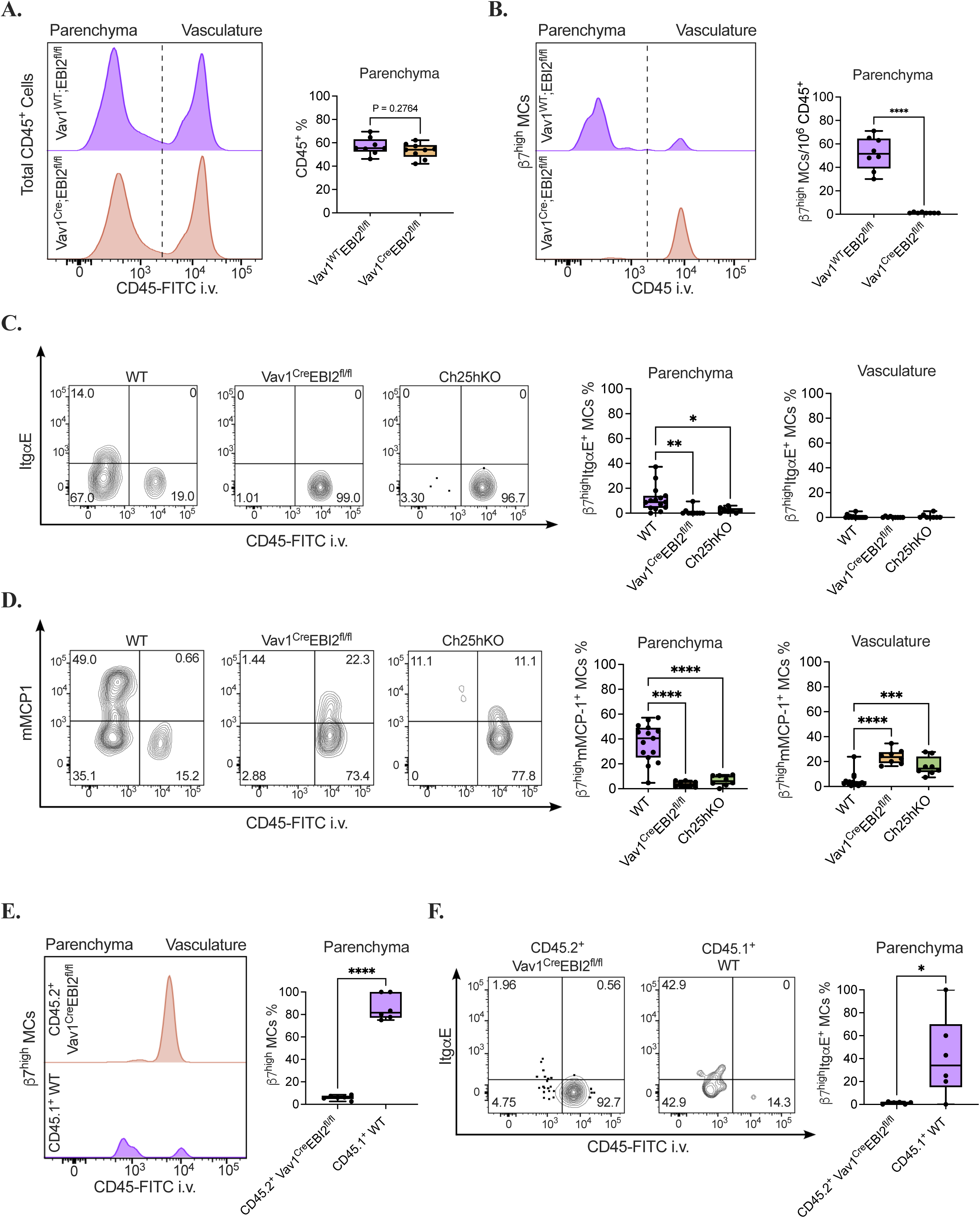
**(A)** Representative histogram showing localization of CD45^+^ leukocytes in Vav1^wt^EBI2^fl/fl^ and Vav1^Cre^EBI2^fl/fl^ mice (left) with quantification of parenchymal localization (right). **(B)** Representative histogram showing β7^high^ MC localization within the lung for Vav1^wt^EBI2^fl/fl^ and Vav1^Cre^EBI2^fl/fl^ mice (left), and quantification of parenchymal β7^high^ MCs as a fraction of total parenchymal leukocytes (right), (n=8-9 from 3 independent experiments, Welch’s t-test). **(C-D)** Representative contour plots showing (**C**) ItgαE or (**D**) mMCP-1 relative to i.v. FITC-CD45 for WT (n=14) Vav1^Cre^EBI2^fl/fl^ (n=8) and Ch25hKO (n=8) mice 24h after the last challenge (left), with quantification of protein-expressing cells in each compartment as a fraction of total β7^high^ MCs (right). (n=8-14 from 3-4 independent experiments, Tukey’s Multiple Comparisons test). **(E)** Representative histogram showing localization of adoptively transferred CD45.1^+^ WT β7^high^ MCs and recipient CD45.2^+^ Vav1^Cre^EBI2^fl/fl^ β7^high^ MCs in Vav1^Cre^EBI2^fl/fl^ host mice 24h after the last challenge (left) and quantification of parenchymal fraction of each population (right). (Paired t-test). **(F)** Representative contour plot showing ItgαE relative to i.v. FITC-CD45 for adoptively transferred CD45.1^+^ WT β7^high^ MCs and recipient β7^high^ CD45.2^+^ Vav1^Cre^EBI2^fl/fl^ MCs in Vav1^Cre^EBI2^fl/fl^ host mice 24h after the last challenge (left) with quantification of parenchymal ItgαE^+^ MCs as a fraction of each population (right). (n=6 from two independent experiments, Paired t-test).

Initially, we observed that expression of maturation-associated markers was restricted to the parenchyma in WT mice. To decipher the relationship between MC maturation and tissue localization, we assessed expression of maturation markers across the three mouse strains. As before, in WT mice cell-surface ItgαE was only detected on parenchymal β7^high^ MCs. No expression was observed in vascular β7^high^ MCs across the three genotypes, indicating that ItgαE induction occurred subsequent to tissue recruitment (Figure 4C). However, while intracellular mMCP-1 was similarly restricted to the parenchyma in WT mice, in the absence of tissue recruitment a subset of vascular β7^high^ MCs in both the Vav1^cre^EBI2^fl/fl^ and Ch25hKO strains contained intracellular mMCP-1, indicating that aspects of MC maturation (and potentially effector function) likely occur prior to recruitment to the tissue (Figure 4D).

Because EBI2/CH25H signaling regulates the migration and positioning of multiple immune cells,^14,15,17,18^ its effects on MCp recruitment could potentially be indirect. Thus, to confirm a direct role for the EBI2/CH25H axis in MCp recruitment, we established an MCp adoptive transfer model. Due to the scarcity of MCps in mice, splenic CD117^+^ progenitors, a population enriched for MCps, were first expanded in CD45.1 WT mice through i.v. injection of IL-3/anti-IL-3 immune complexes^41^ (Figure S4C). Splenic CD117^+^ cells were then flow-sorted 48h after treatment and transferred i.v. into CD45.2 Vav1^cre^EBI2^fl/fl^ recipient mice 24h before the first and third DerP challenges, with mice sacrificed 24 hours after the third challenge (Figure S4D-E). After sacrifice, CD45.1 (WT) β7^high^ MCs were only observed in the lungs of mice receiving adoptive transfer (Figure S4F). Upon analysis of localization, donor CD45.1 WT β7^high^ MCs were predominantly found within the parenchyma of the lung, while as before recipient CD45.2 Vav1^cre^EBI2^fl/fl^ β7^high^ MCs were restricted to the vasculature. A subset of recruited CD45.1 MCs further exhibited cell surface ItgaE expression, indicating that these cells had begun to mature following recruitment to the lung (Figure 4E-F). Thus, our findings together indicate that the EBI2/CH25H axis is responsible for directing pulmonary MCp recruitment during T2I. Additionally, the presence of mMCP-1^+^ β7^high^ MCs within the vasculature compartment further suggests that aspects of MCp maturation precede their entry into the lung.

## Discussion

Leveraging *in vivo* labeling of immune cells within the lung vasculature, we were able to follow the trajectory of inflammation-expanded MCs from rare circulating progenitors to an expanded, maturing population within the lung parenchyma. Previously, we and others reported that MCps were rare but present in the naïve lung^5–7^. Here, we find that these MCps are in fact restricted to the vasculature under homeostatic conditions and only transition to the parenchyma in response to inflammation. β7^high^ MCs were rapidly recruited to the parenchyma following allergen challenge where they continued to expand for at least five days following the final challenge. The delayed expansion of β7^high^ MCs relative to the peak of inflammation suggests they may not play a pro-inflammatory role in the initial response to aeroallergens. Indeed, β7^high^ MCs were recently reported to play an important anti-inflammatory role through secreting the soluble IL-33 “decoy” receptor^40^, potentially indicating that this delayed MC expansion is related to the resolution of inflammation. Alternatively, histologic studies indicate that mucosal MCs are retained in the lung for months after allergen exposure^42^, potentially indicating a sentinel role for inflammation-expanded MCs in which they are retained and poised to rapidly restart inflammation upon secondary allergen exposure. Thus, β7^high^ MCs exhibit unique expansion dynamics among lung granulocytes and likely play distinct roles at different stages of inflammation.

MCps in both mouse and human expressed a surprisingly limited repertoire of chemotactic receptors, with EBI2 as the only highly expressed receptor shared between species. Human MCps displayed cell-surface EBI2 expression and migrated towards 7α,25-DHC in an EBI2-dependent manner, while murine MCp recruitment to the lung was absent in mice lacking either EBI2 or Ch25h, supporting a key role for this receptor in mediating MCp migration in both species. The effects of EBI2 were MCp-intrinsic, as WT MCps were recruited to the lung parenchyma of Vav1^cre^EBI2^fl/fl^ mice following adoptive transfer, while recipient EBI2-deficient MCps were excluded. Given the limited repertoire of chemotactic receptors expressed by MCps, our findings raise the possibility that EBI2 may also contribute to MCp recruitment to other tissues, such as the intestine during food allergy. Notably, *GPR183* has also been reported in MC_T_ cells from nasal polyps^43^, suggesting that its expression may persist during MC maturation and potentially contribute to mature MC function. Similarly, *CH25H* expression was highly conserved in venous ECs across species, suggesting the endothelium may serve as a local source of oxysterols promoting MCp recruitment. However, Ch25h-dependent oxysterol production by fibroblasts and basal epithelial cells has been implicated in tissue-resident macrophage development and T cell positioning, respectively^17,44,45^. Thus, contributions from other Ch25h-expressing stromal populations cannot be excluded.

Interestingly, blockade of MCp recruitment to the lung was associated with the emergence mMCP-1 expression among vascular β7^high^ MCs. This finding was unexpected, as MCps are thought to undergo maturation only after entering peripheral tissues^46^. These data therefore suggest the existence of a long-range signaling axis that promotes MCp maturation prior to tissue entry. Such an axis may also relate to the increased numbers of circulating MCps observed in allergic asthmatics following allergen exposure and the association between MCp burden and impaired lung function in asthmatics^47,48^. Consistent with these human observations, the circulating MCp frequency in our study was elevated at 24h following allergen challenge. Recent studies indicate that therapeutic inhibition of IL-5 in asthmatics reduces circulating MCp frequency, suggesting that IL-5 may represent one such long-range signal^49^. More broadly, our findings raise the possibility that qualitative changes in circulating MCps, in addition to their abundance, may serve as a more informative indicator of allergic disease activity and severity. Overall, our findings establish the EBI2/CH25H axis as a key regulator of MCp recruitment during T2I.

## Acknowledgments

We thank members of the Dwyer lab for helpful discussion and feedback. We thank Junning Case, Tamara Salloum and Caitlin Wong from the Center for Cellular Profiling at Brigham and Women’s Hospital for assistance with single-cell RNA sequencing and technical support. This work was supported by the NIAID awards R21Al186023, K22Al146281 and NHLBI R01HL174622, the Hearst young investigator award and generous contributions of the Vinik family.

## Author contributions

Conceptualization, H.P., N.B. and D.D.; methodology, H.P., C.N., R.S., K.M., and A.P.; resources, R.K., T.W. and N.B.; writing-original draft, H.P. and D.D.; supervision, D.D.; funding acquisition, D.D.

## STAR★Methods

### Experimental model and study participant details

#### Mice for *in vivo* animal studies

C57Bl6 (**RRID: IMSR_JAX:000664**) and Ch25hKO (**RRID: IMSR_JAX:016263**) mice were purchased from the Jackson Laboratory and bred in-house. To generate Vav1^Cre^EBI2^fl/fl^ mice, Vav1^Cre/WT^ mice (purchased from the Jackson Laboratory (**RRID: IMSR_JAX:**035670)) were crossed with previously described^50^ EBI2^fl/fl^ (B6.Gpr183^flox/flox^) mice, with Vav1^WT^ EBI2^fl/fl^ littermates used as controls. All mice were 7-14 weeks old of both sexes and housed in a pathogen-free facility at Brigham and Women’s Hospital with ad libitum food and water and a standard twelve-hour light and dark cycle.

#### Induction of T2I

All mice were anesthetized with isoflurane prior to sensitization via intraperitoneal (i.p.) injection of 50μl DerP (3.75μg) in a 1:1 HBSS/Alum solution or HBSS/Alum alone, on day 0. This was followed by three intranasal (i.n.) challenges with either 25μl DerP (7.5μg) in HBSS or HBSS alone on days 15, 18 and 21. Mice were euthanized at 24, 72 or 120 hours after the final challenge. To label CD45+ cells within the vasculature, mice received a retro-orbital injection of 6μg FITC-CD45 antibody in 100μl, administered three minutes prior to euthanasia.

#### Human peripheral blood collection

Buffy coats from de-identified consented donors were purchased from ZenBio, a BioIVT company (Durham, NC). Mononuclear cells were isolated using Ficoll density gradient centrifugation and CD34^+^ cells were isolated using a CD34 MicroBead UltraPure Kit following the manufacturer’s protocol. EBI2 and CXCR4 levels were evaluated by flow cytometry compared to isotype control.

### Method details

#### Flow cytometry

MCs were identified as lineage^-^(SiglecF, F4/80, NK1.1, CD11c, TCRβ, CD19)CD45^+^IgE^+^FCεRI^+^CD117^+^Itgβ7^high^. For the adoptive transfer experiment CD45.1 was added to the panel. CD103 (ItgαE) and mMCP-1 expression were used as maturation markers. Anti-mMCP-1 was conjugated to Alexa Fluor 647 according to the manufacturer’s protocol. mMCP-1 intracellular staining was conducted using the BD Cytofix/Cytoperm Fixation/Permeabilization kit according to manufacture instructions. Cells were stained for surface markers 20min prior to fixation and permeabilization. Eosinophils were gated based on their Lineage^-^(NK1.1, CD11c, TCRβ,CD19)CD45^+^SiglecF^+^. Basophils were identified as Lineage^-^(NK1.1, CD11c, TCRβ,CD19)CD45^+^SiglecF^-^Ly6G^-^CD49b^+^. For scRNA-seq MCps were sorted from the spleen of naïve mice and identified as lineage^-^(SiglecF, F4/80, NK1.1, CD11c, TCRβ,CD19)CD117^+^CD16/32^+^. Endothelial and epithelial cells were sorted from the lungs of control and challenged mice and identified as CD45^-^CD31^+^ and CD45^-^CD326^+^, respectively. Human MCps were gated as Lineage^-^(CD3, CD19, CD11b, CD11c, CD56)FCεRI^+^CD117^+^. For the transwell assay MCps were identified as CD117^+^/Itgβ7^high^. Flow cytometry detection and sorting were conducted using BD FACSCanto II/FACSDiva software and Sony SH800/Sony cell sorter software, respectively.

#### Tissue collection and processing

Lungs were harvested from control and challenged mice of both sexes, diced with razor blades and added into the digestion buffer (600U/ml collagenase IV, 1.88U/ml Dispase, 50μg/ml DNase, 10% FBS in RPMI 1640). The samples were set on a shaker at 37^°^C for 45 minutes. During the 45 minutes, the samples were mechanically dissociated one time with 16G and twice with 18G needles. The samples were filtered through a 100μm cell strainer and spun down. Red blood cells were lysed by incubating the samples with 3 ml of 1X RBC lysis buffer for 8 min on ice. The reaction was neutralized by adding 3ml of HBSS + 2mM EDTA and the cells were spun down. Leukocytes were enriched by 40% Percoll gradient centrifugation (600RCF, 20 min) and stained for surface and intracellular markers. For the scRNA-seq, the epithelial/endothelial-enriched interface was collected. Spleens were harvested from naive 8 weeks old C57BL/6J mice pooled from 2 males and 2 females. Spleen tissue was mechanically dissociated using the back of a 1ml syringe plunger through a 100μM cell strainer into a 6-plate well containing HBSS+1mM EDTA solution. Cell pellets were collected and red blood cells were lysed as described above prior to B cell and T cell depletion using Dynabeads Mouse Pan T and Pan B according to the manufacture instruction, after which cells were stained for surface markers.

#### Trans-well migration assay

Cells were cultured overnight at 150,000 cells/ml in StemSpan SFEM media containing 100ng/ml SCF and 1ng/ml IL-3. The day after, cells were seeded onto a 5μm pore size membrane of a 24-well trans-well insert at 200,000 cells/100μl in migration assay medium (HBSS + 0.1% BSA) containing either 0.5% EtoH as vehicle or 15nM NIBR189 and incubated for 30 minutes prior to the addition of 600μl migration assay medium containing either Vehicle (1% EtoH) or 10nM 7α,25-DHC. Cells were incubated for 4h before cells were collected from the upper and lower chambers, after which MCp migration was analyzed by flow cytometry.

### Single-cell RNA sequencing

#### Sample Collection and Preparation

For single-cell sequencing of mouse MCps CD117^+^CD16/32^+^ cells were sorted from the spleen of 7-week-old C57BL/6J mice (2 males and 2 females). For endothelial and epithelial cell analysis, CD45^-^CD31^+^ and CD45^-^CD326^+^ cells, respectively, were isolated from the mouse lungs of 12-week-old mice including HBSS-treated controls (2 males and 2 females) and HDM-challenged mice (2 males and 2 females). Cells from each sample were stained with one of four mouse TotalSeq-A cell hashing antibodies: [Hashtag 1: ACCCACCAGTAAGAC; Hashtag 2: GGTCGAGAGCATTCA; Hashtag 3: CTTGCCGCATGTCAT; Hashtag 4: AAAGCATTCTTCACG].

#### Single-Cell Encapsulation and Library Preparation

ScRNA-seq experiments were performed by the Center for Cellular Profiling at Brigham and Women’s Hospital. Briefly, 30,000 cells were resuspended in 0.4% BSA in PBS at a concentration of 1,000 cells per μl, and loaded onto a single lane of a Chromium chip (10X Genomics) for encapsulation in lipid droplets, using the Single Cell 3′kit V3.1 (10X Genomics). cDNA synthesis, gene expression and protein library generation were performed according to the 10X Genomics protocol (CG000317_ChromiumNextGEMSingleCell3-v3.1_CellSurfaceProtein_RevE). The generated gene expression libraries were sequenced to an average of 30,000 reads per cell, and the surface protein libraries to an average of 5,000 reads per cell on an Illumina Novaseq platform at the Molecular Biology Core Facilities, Dana-Farber Cancer Institute. ScRNA-seq reads were processed using the Cell Ranger Multi v10.0.0 pipeline with the include-introns option set to TRUE and aligned against the mouse GRCm39-2024-A reference transcriptome. UMI counts per putative cell were generated to construct gene-barcode matrices.

#### Quality Control and Data Integration

Single-cell RNA-seq data were processed and analyzed using the Seurat package (v5.2.1) in R^51^. Gene-barcode matrices were first filtered to retain high-quality cells based on the number of detected genes, total UMI counts, and mitochondrial gene content. Following normalization and identification of highly variable features, data from multiple samples or conditions were integrated using the Harmony algorithm^52^ to correct for batch effects while preserving biological variation. Dimensionality reduction was performed using principal component analysis (PCA), and the top principal components were used to construct a shared nearest neighbor (SNN) graph for clustering. Uniform Manifold Approximation and Projection (UMAP) was used for visualization of the cell clusters in two dimensions. Individual replicates were distinguished based on hashtag detection, and sex assigned based on expression of transcripts restricted to female (*Xist, Tsix*) or male (*Ddx3y, Eif2s3y, Kdm5d, Uty*). Cells containing multiple hashtags or co-expressing male and female genes were excluded as doublets. After QC analysis, clusters enriched for Kit expression (splenic progenitors) or *Pecam1* and/or *Epcam* (stromal cells) were computationally isolated for downstream analysis. For splenic progenitors, the first 8 harmony components were chosen used to construct a SNN graph and UMAP with clusters were determined at a resolution of 0.3. For endothelial cells, the first 8 harmony components were chosen used to construct a SNN graph and UMAP with clusters were determined at a resolution of 0.3. For Epithelial cells, the first 8 harmony components were chosen used to construct a SNN graph and UMAP with clusters were determined at a resolution of 0.1. In all cases, harmony components were chosen following visual inspection of the resulting elbow plot and resolution chosen following Clustree analysis based on cluster stability over multiple resolutions^53^.

For re-analysis of human circulating progenitor cells, cell x gene matrices were obtained from Wu et al and Quaranta et al.^23,24^ via the NCBI Gene Expression Omnibus (accession numbers GSE184351 and GSE253485, respectively). Progenitor populations from each dataset were identified based on *CD34* expression and computationally combined. Datasets were integrated using Harmony, with donor and dataset of origin designated as sources of variance. The first 12 harmony components were chosen to construct an SNN graph and UMAP embeddings following visual inspection of the elbow plot, and clusters were determined at a resolution of 0.3, after which progenitor populations were identified via differential gene expression analysis. For re-analysis of existing human sinonasal endothelial cells, FastQ files from Wang et al^34^ were obtained from the China National Center for Bioinformation Genome Sequence Archive, accession #HRA000772 and analyzed using Seurat and Harmony. Endothelial cells were selected based on canonical marker gene expression profile. After subsetting, the first 8 harmony components were chosen to construct an SNN graph and UMAP embeddings following visual inspection of the elbow plot, and clusters were determined at a resolution of 0.2 based on Clustree analysis.

#### Marker Gene Identification

Marker genes for each cluster were identified using the FindMarkers() function in Seurat with the Wilcoxon rank-sum test. Genes with an adjusted p-value (Padj) threshold of 0.05 and an average log2 fold change >1 were designated as differentially expressed and used to annotate cell clusters. Markers were compared with previously reported cell type-specific markers to assign cluster identities^23,24,26,27,34,35^

### Adoptive Transfer

CD45.1 WT donor mice were treated with IL3/anti-IL3 antibody complex (0.1mg/mL IL-3 and 0.05mg/mL anti-IL-3) 48h before spleen harvest, as described above. Lin^-^CD117^+^ cells were sorted and cultured overnight in RPMI supplemented with L-glutamine, 10% FCS, 1x penicillin/streptomycin, 1x non-essential amino acids (NEAA), β-mercaptoethanol (1:1000) and recombinant IL3 (20ng/ml). Following culture, cells were pelleted by centrifugation at 400 x g for 5min, resuspended in PBS, and retro-orbitally injected into Vav1^Cre^EBI2^fl/fl^ recipient mice 24h before the first and final challenge. For each transfer, spleens from three donor mice were pooled to provide cells for two recipient mice.

### Quantification and statistical analysis

All statistical analyses were performed using GraphPad Prism 10. Differences between two groups were assessed using a Welch’s t-test for unpaired data or paired t-test for paired data. For comparisons of three or more groups, one-way ANOVA with Tukey’s multiple comparisons test was applied. Differential expression of CH25H and CYP7B1 between control and T2I samples in humans and mice was assessed using the FindMarkers function with the default Wilcoxon rank-sum test. Data are presented as min-to-max box and violin plots with individual data points shown throughout. A p-value of less than 0.05 was considered statistically significant with * p<0.05, **p<0.01, ***p<0.001, **** p<0.0001.

## Key resources table

| REAGENT or RESOURCE | SOURCE | IDENTIFIER |
|---|---|---|
| Antibodies |  |  |
| FITC anti-mouse CD45 Antibody (Clone 30-F11) | BioLegend | Cat#103108; RRID: AB_312973 |
| FITC anti-mouse CD45.2 Antibody (Clone 104) | BioLegend | Cat#109806; RRID: AB_313443 |
| APC anti-mouse CD45.1 Antibody (Clone A20) | BioLegend | Cat# 110714; RRID: AB_313503 |
| Brilliant Violet 421™ anti-mouse CD45 Antibody (Clone 30-F11) | BioLegend | Cat#103134; RRID: AB_2562559 |
| PerCP/Cyanine5.5 anti-mouse CD170 (Siglec-F) Antibody (Clone S17007L) | BioLegend | Cat#155526; RRID: AB_2890714 |
| PerCP/Cyanine5.5 anti-mouse F4/80 Antibody (Clone BM8) | BioLegend | Cat#123128; RRID: AB_893484 |
| PerCP/Cyanine5.5 anti-mouse NK-1.1 Antibody (Clone PK136) | BioLegend | Cat# 108728; RRID: AB_2132705 |
| PerCP/Cyanine5.5 anti-mouse CD11c Antibody (Clone N418) | BioLegend | Cat# 117328; RRID: AB_2129641 |
| PerCP/Cyanine5.5 anti-mouse/human CD11b Antibody (Clone M1/70) | BioLegend | Cat# 101228; RRID: AB_893232 |
| PerCP/Cyanine5.5 anti-mouse CD19 Antibody (Clone 6D5) | BioLegend | Cat# 115534; RRID: AB_2072925 |
| PerCP/Cyanine5.5 anti-mouse TCR β chain Antibody (Clone H57-597) | BioLegend | Cat# 109228; RRID: AB_1575173 |
| PE/Cyanine7 anti-mouse CD117 (c-Kit) Antibody (Clone 2B8) | BioLegend | Cat# 105814; RRID: AB_313223 |
| PE anti-mouse FcεRIα Antibody (Clone MAR-1) | BioLegend | Cat# 134308; RRID: AB_1626095 |
| PE anti-mouse IgE Antibody (Clone RME-1) | BioLegend | Cat# 406908; RRID: AB_493290 |
| BD OptiBuild™ BV510 Rat Anti-Mouse Integrin β7 Chain (Clone M293) | BD Biosciences | Cat# 743788; RRID: AB_2741756 |
| APC/Cyanine7 anti-mouse CD103 Antibody (Clone 2E7) | BioLegend | Cat# 121432; RRID: AB_2566552 |
| PE anti-mouse CD170 (Siglec-F) Antibody (Clone S17007L) | BioLegend | Cat# 155506; RRID: AB_2750235 |
| APC anti-mouse CD49b Antibody (Clone HMα2) | BioLegend | Cat# 103516; RRID: AB_2566101 |
| APC/Cyanine7 anti-mouse/human CD11b Antibody (Clone M1/70) | BioLegend | Cat# 101226; RRID: AB_830642 |
| Brilliant Violet 510™ anti-mouse Ly-6G Antibody (Clone 1A8) | BioLegend | Cat# 127633; RRID: AB_2562937 |
| Brilliant Violet 421™ anti-mouse CD31 Antibody (Clone 390) | BioLegend | Cat# 102424; RRID: AB_2650892 |
| PE anti-mouse CD326 (Ep-CAM) Antibody (Clone G8.8) | BioLegend | Cat# 118206; RRID: AB_1134172 |
| APC anti-mouse CD45 Antibody (Clone 13/2.3) | BioLegend | Cat# 147708; RRID: AB_2563540 |
| Brilliant Violet 421™ anti-mouse CD16/32 Antibody (Clone 93) | BioLegend | Cat# 101332; RRID: AB_2650889 |
| MCPT-1 (mMCP-1) Monoclonal Antibody (Clone RF6.1) | Invitrogen | Cat# 14-5503-82; RRID: AB_10854869 |
| PE anti-human GPR183 (EBI2) Antibody (Clone SA313E4) | BioLegend | Cat# 368912; RRID: AB_2632945 |
| PE Mouse IgG2a, κ Isotype Ctrl (FC) Antibody (Clone MOPC-173) | BioLegend | Cat# 400214; RRID: AB_2800438 |
| APC anti-human CD184 (CXCR4) Antibody (Clone 12G5) | BioLegend | Cat# 306510; RRID: AB_314616 |
| APC Mouse IgG2a, κ Isotype Ctrl Antibody (Clone MOPC-173) | BioLegend | Cat# 400220; RRID: AB_326468 |
| Alexa Fluor® 488 anti-human CD117 (c-kit) Antibody | BioLegend | Cat# 313234; RRID: AB_2566221 |
| Brilliant Violet 510™ anti-human FcεRIα Antibody | BioLegend | Cat# 334626; RRID: AB_2564291 |
| APC anti-human/mouse Integrin β7 Antibody | BioLegend | Cat# 321207; RRID: AB_571965 |
| PerCP/Cyanine5.5 anti-human CD3 Antibody | BioLegend | Cat# 317336; RRID: AB_2561628 |
| PerCP/Cyanine5.5 anti-human CD19 Antibody | BioLegend | Cat# 302230; RRID: AB_2073119 |
| PerCP/Cyanine5.5 anti-human CD11b Antibody | BioLegend | Cat# 301328; RRID: AB_10933428 |
| PerCP/Cyanine5.5 anti-human CD11c Antibody | BioLegend | Cat# 301624; RRID: AB_10640733 |
| PerCP/Cyanine5.5 anti-human CD56 (NCAM) Antibody | BioLegend | Cat# 362506; RRID: AB_2563915 |
| TotalSeq™-A0301 anti-mouse Hashtag 1 Antibody | BioLegend | Cat# 155801; RRID: AB_2750032 |
| TotalSeq™-A0302 anti-mouse Hashtag 2 Antibody | BioLegend | Cat# 155803; RRID: AB_2750033 |
| TotalSeq™-A0303 anti-mouse Hashtag 3 Antibody | BioLegend | Cat# 155805; RRID: AB_2750034 |
| TotalSeq™-A0304 anti-mouse Hashtag 4 Antibody | BioLegend | Cat# 155807; RRID: AB_2750035 |
| Biological samples |  |  |
| Human LRS Chamber 10-20mls | ZenBio, Inc. | Cat#: SER-LRS-SDS |
| Human Peripheral Blood | Brigham and Women’s Hospital | N/A |
| Chemicals, peptides, and recombinant proteins |  |  |
| Mouse IL-3 Recombinant Protein, PeproTech® | Thermo Fisher | Cat# 213-13-100UG |
| Collagenase, Type IV | Worthington | Cat# LS004188;<br>CAS: 9001-12-1 |
| 7-AAD Viability Staining Solution | BioLegend | Cat# 420404 |
| Imject™ Alum | Thermo Fisher | Cat# 77161 |
| 7α,25-dihydroxy Cholesterol | Cayman Chemicals | Cat# 11032;<br>CAS: 64907-22-8 |
| NIBR189 | Cayman Chemicals | Cat# 18792;<br>CAS: 1599432-08-2 |
| Penicillin-Streptomycin (10,000 U/mL) | Thermo Fisher | Cat# 15140122 |
| DNase I | Sigma-Aldrich | Cat# 10104159001; CAS: 9003-98-9 |
| Dispase II, powder | Thermo Fisher | Cat# 17105041; CAS: 9001-92-7 |
| eBioscience™ 10X RBC Lysis Buffer (Multi-species) | Thermo Fisher | Cat# 00-4300-54; CAS: 12125-02-9 |
| Dynabeads™ Mouse Pan T (Thy1.2) | Thermo Fisher | Cat# 11443D |
| Dynabeads™ Mouse Pan B (B220) | Thermo Fisher | Cat# 11441D |
| Greer Laboratories Inc Mite, House Dust 2.5mL Vial B82 | Fisher Scientific | Cat# NC9756554 |
| Ficoll-Paque™ PLUS density gradient media | Cytiva | Cat# 17144003 |
| Fetal Bovine Serum, Value | Thermo Fisher | Cat# A5256801 |
| PBS, pH 7.4 | Thermo Fisher | Cat# 10010023 |
| 2-Mercaptoethanol | Thermo Fisher | Cat# 21985023; CAS: 60-24-2 |
| HEPES (1M) | Thermo Fisher | Cat# 15630080; CAS: 7365-45-9 |
| Percoll density gradient media | Cytiva | Cat# 17089101 |
| EDTA (0.5 M, pH 8.0) | Boston BioProducts | Cat# BM-150-250ml; CAS: 13235-36-4 / 6381-92-6 |
| Isospire™ (isoflurane) Inhalation Anesthetic | Patterson Veterinary | Cat# 78948943; CAS: 26675-46-7 |
| MEM Non-essential Amino Acid Solution (100×) | Sigma-Aldrich | Cat# M7145 |
| Bovine Serum Albumin | Sigma-Aldrich | Cat# A3059; CAS: 9048-46-8 |
| Corning® HBSS (Hank’s Balanced Salt Solution) | Corning | Cat# 21-022-CV |
| Corning® RPMI 1640 | Corning | Cat# 10-040-CV |
| Critical commercial assays |  |  |
| Alexa Fluor™ 647 Antibody Labeling Kit | Thermo Fisher | Cat# A20186 |
| BD Cytofix/Cytoperm™ Fixation/Permeabilization Kit | BD Biosciences | Cat# 554714 |
| CD34 MicroBead Kit UltraPure, human | Miltenyi Biotec | Cat# 130-100-453 |
| Deposited data |  |  |
| Single-cell RNA sequencing of human peripheral blood progenitors captures early mast cell differentiation | Wu C et al<sup>23</sup> | GEO: GSE184351 |
| Circulating Hematopoietic Stem/Progenitor Cell subsets contribute to human hematopoietic homeostasis | Quaranta P et al<sup>24</sup> | GEO: GSE253485 |
| scRNA-seq data of heterogeneous Chronic Rhinosinusitis subtypes | Wang et al<sup>34</sup> | GSA: HRA000772 |
| scRNA-seq data of mouse splenic MCps | This paper | N/A |
| scRNA-seq data of mouse Epcam<sup>+</sup> and Pecam<sup>+</sup> pulmonary cells | This paper | N/A |
| Experimental models: Organisms/strains |  |  |
| C57BL/6J | The Jackson Laboratory | Strain: #000664; RRID: IMSR_JAX:000664 |
| B6.Cg-Tg(VAV1-cre)1Graf/MdfJ | The Jackson Laboratory | Strain: #035670; RRID: IMSR_JAX:035670 |
| B6.Gpr183<sup>flox/flox</sup> | Emgard et al. <sup>50</sup> | N/A |
| B6.129S6-Ch25htm1Rus/J | The Jackson Laboratory | Strain: # 016263; RRID: IMSR_JAX:016263 |
| Software and algorithms |  |  |
| BD FACSDiva Software v9.0 | BD Biosciences | RRID:SCR_001456 |
| Sony Cell Sorter Software | Sony | N/A |
| RStudio 2023.06.0, build 421 | Posit | RRID:SCR_000432 |
| Seurat package (v5.2.1) | Hao Y et al<sup>51</sup> | RRID:SCR_016341 |
| dplyr package (v1.1.4) | Posit | RRID:SCR_016708 |
| Harmony (v1.2.3) | Korsunsky I et al<sup>52</sup> | RRID:SCR_022206 |
| Clustree (v0.5.1) | Zappia et al<sup>53</sup> | RRID:SCR_016293 |
| Prism 11.1.0 | GraphPad | RRID:SCR_002798 |
| FlowJo 10.10.1 | FlowJo | RRID:SCR_008520 |
| Inkscape 1.4.0 | Inkscape | RRID:SCR_014479 |
| BioRender | BioRender | RRID:SCR_018361 |
| Other |  |  |
| Corning® 6.5 mm Transwell® with 5.0 µm Pore Polycarbonate Membrane Insert, Sterile | Corning | Cat# 3421 |
| Fisherbrand™ Sterile Cell Strainer (100µM) | Fisher Scientific | Cat# 01-001-770 |
| Sony SH800S Cell Sorter | Sony | RRID:SCR_018066 |
| Canto II Flow Cytometer | BD Biosciences | RRID:SCR_018056 |

## References

1. Balzar, S., Fajt, M.L., Comhair, S.A., Erzurum, S.C., Bleecker, E., Busse, W.W., Castro, M., Gaston, B., Israel, E., Schwartz, L.B., et al. (2011). Mast cell phenotype, location, and activation in severe asthma. Data from the Severe Asthma Research Program. Am J Respir Crit Care Med 183, 299–309. 10.1164/rccm.201002-0295OC.

2. Takabayashi, T., Kato, A., Peters, A.T., Suh, L.A., Carter, R., Norton, J., Grammer, L.C., Tan, B.K., Chandra, R.K., Conley, D.B., et al. (2012). Glandular mast cells with distinct phenotype are highly elevated in chronic rhinosinusitis with nasal polyps. J Allergy Clin Immunol 130, 410–420 e415. 10.1016/j.jaci.2012.02.046.

3. Abonia, J.P., Blanchard, C., Butz, B.B., Rainey, H.F., Collins, M.H., Stringer, K., Putnam, P.E., and Rothenberg, M.E. (2010). Involvement of mast cells in eosinophilic esophagitis. J Allergy Clin Immunol 126, 140–149. 10.1016/j.jaci.2010.04.009.

4. Bentley, A.M., Jacobson, M.R., Cumberworth, V., Barkans, J.R., Moqbel, R., Schwartz, L.B., Irani, A.M., Kay, A.B., and Durham, S.R. (1992). Immunohistology of the nasal mucosa in seasonal allergic rhinitis: increases in activated eosinophils and epithelial mast cells. J Allergy Clin Immunol 89, 877–883. 10.1016/0091-6749(92)90444-7.

5. Derakhshan, T., Samuchiwal, S.K., Hallen, N., Bankova, L.G., Boyce, J.A., Barrett, N.A., Austen, K.F., and Dwyer, D.F. (2021). Lineage-specific regulation of inducible and constitutive mast cells in allergic airway inflammation. J Exp Med 218. 10.1084/jem.20200321.

6. Gurish, M.F., Tao, H., Abonia, J.P., Arya, A., Friend, D.S., Parker, C.M., and Austen, K.F. (2001). Intestinal mast cell progenitors require CD49dbeta7 (alpha4beta7 integrin) for tissue-specific homing. J Exp Med 194, 1243–1252. 10.1084/jem.194.9.1243.

7. Abonia, J.P., Hallgren, J., Jones, T., Shi, T., Xu, Y., Koni, P., Flavell, R.A., Boyce, J.A., Austen, K.F., and Gurish, M.F. (2006). Alpha-4 integrins and VCAM-1, but not MAdCAM-1, are essential for recruitment of mast cell progenitors to the inflamed lung. Blood 108, 1588–1594. 10.1182/blood-2005-12-012781.

8. Pajulas, A., Fu, Y., Cheung, C.C.L., Chu, M., Cannon, A., Alakhras, N., Zhang, J., Ulrich, B.J., Nelson, A.S., Zhou, B., and Kaplan, M.H. (2023). Interleukin-9 promotes mast cell progenitor proliferation and CCR2-dependent mast cell migration in allergic airway inflammation. Mucosal Immunol 16, 432–445. 10.1016/j.mucimm.2023.05.002.

9. Abonia, J.P., Austen, K.F., Rollins, B.J., Joshi, S.K., Flavell, R.A., Kuziel, W.A., Koni, P.A., and Gurish, M.F. (2005). Constitutive homing of mast cell progenitors to the intestine depends on autologous expression of the chemokine receptor CXCR2. Blood 105, 4308–4313. 10.1182/blood-2004-09-3578.

10. de Freitas, F.A., Levy, D., Reichert, C.O., Cunha-Neto, E., Kalil, J., and Bydlowski, S.P. (2022). Effects of Oxysterols on Immune Cells and Related Diseases. Cells 11. 10.3390/cells11081251.

11. Pereira, J.P., Kelly, L.M., Xu, Y., and Cyster, J.G. (2009). EBI2 mediates B cell segregation between the outer and centre follicle. Nature 460, 1122–1126. 10.1038/nature08226.

12. Baptista, A.P., Gola, A., Huang, Y., Milanez-Almeida, P., Torabi-Parizi, P., Urban, J.F., Jr., Shapiro, V.S., Gerner, M.Y., and Germain, R.N. (2019). The Chemoattractant Receptor Ebi2 Drives Intranodal Naive CD4(+) T Cell Peripheralization to Promote Effective Adaptive Immunity. Immunity 50, 1188–1201 e1186. 10.1016/j.immuni.2019.04.001.

13. Gatto, D., Wood, K., Caminschi, I., Murphy-Durland, D., Schofield, P., Christ, D., Karupiah, G., and Brink, R. (2013). The chemotactic receptor EBI2 regulates the homeostasis, localization and immunological function of splenic dendritic cells. Nat Immunol 14, 446–453. 10.1038/ni.2555.

14. Hannedouche, S., Zhang, J., Yi, T., Shen, W., Nguyen, D., Pereira, J.P., Guerini, D., Baumgarten, B.U., Roggo, S., Wen, B., et al. (2011). Oxysterols direct immune cell migration via EBI2. Nature 475, 524–527. 10.1038/nature10280.

15. Liu, C., Yang, X.V., Wu, J., Kuei, C., Mani, N.S., Zhang, L., Yu, J., Sutton, S.W., Qin, N., Banie, H., et al. (2011). Oxysterols direct B-cell migration through EBI2. Nature 475, 519–523. 10.1038/nature10226.

16. Yi, T., Wang, X., Kelly, L.M., An, J., Xu, Y., Sailer, A.W., Gustafsson, J.A., Russell, D.W., and Cyster, J.G. (2012). Oxysterol gradient generation by lymphoid stromal cells guides activated B cell movement during humoral responses. Immunity 37, 535–548. 10.1016/j.immuni.2012.06.015.

17. Bub, L., Evren, E., Verwaerde, S., Ruscitti, C., Vanneste, D., Ghosh, P., Gao, Y., Sleiers, N., Deng, R., Lopez Montes, M., et al. (2026). Sensing of metabolic signals via GPR183 promotes occupation of lung macrophage niches by monocytes. J Exp Med 223. 10.1084/jem.20252667.

18. Bohrer, A.C., Castro, E., Tocheny, C.E., Assmann, M., Schwarz, B., Bohrnsen, E., Makiya, M.A., Legrand, F., Hilligan, K.L., Baker, P.J., et al. (2022). Rapid GPR183-mediated recruitment of eosinophils to the lung after Mycobacterium tuberculosis infection. Cell Rep 40, 111144. 10.1016/j.celrep.2022.111144.

19. James, B.N., Oyeniran, C., Sturgill, J.L., Newton, J., Martin, R.K., Bieberich, E., Weigel, C., Maczis, M.A., Palladino, E.N.D., Lownik, J.C., et al. (2021). Ceramide in apoptosis and oxidative stress in allergic inflammation and asthma. J Allergy Clin Immunol 147, 1936–1948 e1939. 10.1016/j.jaci.2020.10.024.

20. Anderson, K.G., Mayer-Barber, K., Sung, H., Beura, L., James, B.R., Taylor, J.J., Qunaj, L., Griffith, T.S., Vezys, V., Barber, D.L., and Masopust, D. (2014). Intravascular staining for discrimination of vascular and tissue leukocytes. Nat Protoc 9, 209–222. 10.1038/nprot.2014.005.

21. Dwyer, D.F., Barrett, N.A., Austen, K.F., and Immunological Genome Project, C. (2016). Expression profiling of constitutive mast cells reveals a unique identity within the immune system. Nat Immunol 17, 878–887. 10.1038/ni.3445.

22. St John, A.L., Rathore, A.P.S., and Ginhoux, F. (2023). New perspectives on the origins and heterogeneity of mast cells. Nat Rev Immunol 23, 55–68. 10.1038/s41577-022-00731-2.

23. Wu, C., Boey, D., Bril, O., Grootens, J., Vijayabaskar, M.S., Sorini, C., Ekoff, M., Wilson, N.K., Ungerstedt, J.S., Nilsson, G., and Dahlin, J.S. (2022). Single-cell transcriptomics reveals the identity and regulators of human mast cell progenitors. Blood Adv 6, 4439–4449. 10.1182/bloodadvances.2022006969.

24. Quaranta, P., Basso-Ricci, L., Jofra Hernandez, R., Pacini, G., Naldini, M.M., Barcella, M., Seffin, L., Pais, G., Spinozzi, G., Benedicenti, F., et al. (2024). Circulating hematopoietic stem/progenitor cell subsets contribute to human hematopoietic homeostasis. Blood 143, 1937–1952. 10.1182/blood.2023022666.

25. Dahlin, J.S., Heyman, B., and Hallgren, J. (2013). Committed mast cell progenitors in mouse blood differ in maturity between Th1 and Th2 strains. Allergy 68, 1333–1337. 10.1111/all.12223.

26. Dahlin, J.S., Hamey, F.K., Pijuan-Sala, B., Shepherd, M., Lau, W.W.Y., Nestorowa, S., Weinreb, C., Wolock, S., Hannah, R., Diamanti, E., et al. (2018). A single-cell hematopoietic landscape resolves 8 lineage trajectories and defects in Kit mutant mice. Blood 131, e1–e11. 10.1182/blood-2017-12-821413.

27. Giladi, A., Paul, F., Herzog, Y., Lubling, Y., Weiner, A., Yofe, I., Jaitin, D., Cabezas-Wallscheid, N., Dress, R., Ginhoux, F., et al. (2018). Single-cell characterization of haematopoietic progenitors and their trajectories in homeostasis and perturbed haematopoiesis. Nat Cell Biol 20, 836–846. 10.1038/s41556-018-0121-4.

28. Alvarado-Vazquez, P.A., Cardenas, E.I., Das, A., and Hallgren, J. (2023). Depletion of Mcpt8-expressing cells reduces lung mast cells in mice with experimental asthma. Allergy 78, 1363–1366. 10.1111/all.15596.

29. Maslowski, K.M., Vieira, A.T., Ng, A., Kranich, J., Sierro, F., Yu, D., Schilter, H.C., Rolph, M.S., Mackay, F., Artis, D., et al. (2009). Regulation of inflammatory responses by gut microbiota and chemoattractant receptor GPR43. Nature 461, 1282–1286. 10.1038/nature08530.

30. Tilley, S.L., Tsai, M., Williams, C.M., Wang, Z.S., Erikson, C.J., Galli, S.J., and Koller, B.H. (2003). Identification of A3 receptor- and mast cell-dependent and -independent components of adenosine-mediated airway responsiveness in mice. J Immunol 171, 331–337. 10.4049/jimmunol.171.1.331.

31. Zhao, X., Yang, L., Chang, N., Hou, L., Zhou, X., Dong, C., Liu, F., Yang, L., and Li, L. (2021). Neutrophil recruitment mediated by sphingosine 1-phosphate (S1P)/S1P receptors during chronic liver injury. Cell Immunol 359, 104243. 10.1016/j.cellimm.2020.104243.

32. Luker, A.J., Wukitch, A., Kulinski, J.M., Ganesan, S., Kabat, J., Lack, J., Frischmeyer-Guerrerio, P., Metcalfe, D.D., and Olivera, A. (2024). Sphingosine-1-Phosphate Receptor 4 links neutrophils and early local inflammation to lymphocyte recruitment into the draining lymph node to facilitate robust germinal center formation. Front Immunol 15, 1427509. 10.3389/fimmu.2024.1427509.

33. Gessier, F., Preuss, I., Yin, H., Rosenkilde, M.M., Laurent, S., Endres, R., Chen, Y.A., Marsilje, T.H., Seuwen, K., Nguyen, D.G., and Sailer, A.W. (2014). Identification and characterization of small molecule modulators of the Epstein-Barr virus-induced gene 2 (EBI2) receptor. J Med Chem 57, 3358–3368. 10.1021/jm4019355.

34. Wang, W., Xu, Y., Wang, L., Zhu, Z., Aodeng, S., Chen, H., Cai, M., Huang, Z., Han, J., Wang, L., et al. (2022). Single-cell profiling identifies mechanisms of inflammatory heterogeneity in chronic rhinosinusitis. Nat Immunol 23, 1484–1494. 10.1038/s41590-022-01312-0.

35. Rodor, J., Chen, S.H., Scanlon, J.P., Monteiro, J.P., Caudrillier, A., Sweta, S., Stewart, K.R., Shmakova, A., Dobie, R., Henderson, B.E.P., et al. (2022). Single-cell RNA sequencing profiling of mouse endothelial cells in response to pulmonary arterial hypertension. Cardiovasc Res 118, 2519–2534. 10.1093/cvr/cvab296.

36. Rock, J.R., Onaitis, M.W., Rawlins, E.L., Lu, Y., Clark, C.P., Xue, Y., Randell, S.H., and Hogan, B.L. (2009). Basal cells as stem cells of the mouse trachea and human airway epithelium. Proc Natl Acad Sci U S A 106, 12771–12775. 10.1073/pnas.0906850106.

37. Thiriot, A., Perdomo, C., Cheng, G., Novitzky-Basso, I., McArdle, S., Kishimoto, J.K., Barreiro, O., Mazo, I., Triboulet, R., Ley, K., et al. (2017). Differential DARC/ACKR1 expression distinguishes venular from non-venular endothelial cells in murine tissues. BMC Biol 15, 45. 10.1186/s12915-017-0381-7.

38. Dang, E.V., McDonald, J.G., Russell, D.W., and Cyster, J.G. (2017). Oxysterol Restraint of Cholesterol Synthesis Prevents AIM2 Inflammasome Activation. Cell 171, 1057–1071 e1011. 10.1016/j.cell.2017.09.029.

39. Takahashi, H., Nomura, H., Iriki, H., Kubo, A., Isami, K., Mikami, Y., Mukai, M., Sasaki, T., Yamagami, J., Kudoh, J., et al. (2021). Cholesterol 25-hydroxylase is a metabolic switch to constrain T cell-mediated inflammation in the skin. Sci Immunol 6, eabb6444. 10.1126/sciimmunol.abb6444.

40. Alhallak, K., Nagai, J., Zaleski, K., Marshall, S., Salloum, T., Derakhshan, T., Hayashi, H., Feng, C., Kratchmarov, R., Lai, J., et al. (2024). Mast cells control lung type 2 inflammation via prostaglandin E(2)-driven soluble ST2. Immunity 57, 1274–1288 e1276. 10.1016/j.immuni.2024.05.003.

41. Li, Y., Qi, X., Zhao, D., Urban, J.F., and Huang, H. (2022). IL-3 Expands Pre-Basophil and Mast Cell Progenitors by Upregulating the IL-3 Receptor Expression. Cell Immunol 374, 104498. 10.1016/j.cellimm.2022.104498.

42. Bankova, L.G., Dwyer, D.F., Liu, A.Y., Austen, K.F., and Gurish, M.F. (2015). Maturation of mast cell progenitors to mucosal mast cells during allergic pulmonary inflammation in mice. Mucosal Immunol 8, 596–606. 10.1038/mi.2014.91.

43. Dwyer, D.F., Ordovas-Montanes, J., Allon, S.J., Buchheit, K.M., Vukovic, M., Derakhshan, T., Feng, C., Lai, J., Hughes, T.K., Nyquist, S.K., et al. (2021). Human airway mast cells proliferate and acquire distinct inflammation-driven phenotypes during type 2 inflammation. Sci Immunol 6. 10.1126/sciimmunol.abb7221.

44. Chen, K.Y., De Giovanni, M., Xu, Y., An, J., Kirthivasan, N., Lu, E., Jiang, K., Brooks, S., Ranucci, S., Yang, J., et al. (2025). Inflammation switches the chemoattractant requirements for naive lymphocyte entry into lymph nodes. Cell 188, 1019–1035 e1022. 10.1016/j.cell.2024.11.031.

45. Frascoli, M., Ferraj, E., Miu, B., Malin, J., Spidale, N.A., Cowan, J., Shissler, S.C., Brink, R., Xu, Y., Cyster, J.G., et al. (2023). Skin gammadelta T cell inflammatory responses are hardwired in the thymus by oxysterol sensing via GPR183 and calibrated by dietary cholesterol. Immunity 56, 562–575 e566. 10.1016/j.immuni.2023.01.025.

46. Gurish, M.F., Pear, W.S., Stevens, R.L., Scott, M.L., Sokol, K., Ghildyal, N., Webster, M.J., Hu, X., Austen, K.F., Baltimore, D., and, et al. (1995). Tissue-regulated differentiation and maturation of a v-abl-immortalized mast cell-committed progenitor. Immunity 3, 175–186. 10.1016/1074-7613(95)90087-x.

47. Salomonsson, M., Malinovschi, A., Kalm-Stephens, P., Dahlin, J.S., Janson, C., Alving, K., and Hallgren, J. (2019). Circulating mast cell progenitors correlate with reduced lung function in allergic asthma. Clin Exp Allergy 49, 874–882. 10.1111/cea.13388.

48. Alvarado-Vazquez, P.A., Mendez-Enriquez, E., Salomonsson, M., Waern, I., Janson, C., Wernersson, S., Malinovschi, A., and Hallgren, J. (2023). Circulating mast cell progenitors increase during natural birch pollen exposure in allergic asthma patients. Allergy 78, 2959–2968. 10.1111/all.15860.

49. Alvarado-Vazquez, P.A., Mendez-Enriquez, E., Salomonsson, M., Kopac, P., Koren, A., Bidovec-Stojkovic, U., Skrgat, S., Simonson, O.E., Yasinska, V., Dahlen, S.E., et al. (2025). Targeting of the IL-5 pathway in severe asthma reduces mast cell progenitors. J Allergy Clin Immunol 155, 1310–1320. 10.1016/j.jaci.2024.10.025.

50. Emgard, J., Kammoun, H., Garcia-Cassani, B., Chesne, J., Parigi, S.M., Jacob, J.M., Cheng, H.W., Evren, E., Das, S., Czarnewski, P., et al. (2018). Oxysterol Sensing through the Receptor GPR183 Promotes the Lymphoid-Tissue-Inducing Function of Innate Lymphoid Cells and Colonic Inflammation. Immunity 48, 120–132 e128. 10.1016/j.immuni.2017.11.020.

51. Hao, Y., Stuart, T., Kowalski, M.H., Choudhary, S., Hoffman, P., Hartman, A., Srivastava, A., Molla, G., Madad, S., Fernandez-Granda, C., and Satija, R. (2024). Dictionary learning for integrative, multimodal and scalable single-cell analysis. Nat Biotechnol 42, 293–304. 10.1038/s41587-023-01767-y.

52. Korsunsky, I., Millard, N., Fan, J., Slowikowski, K., Zhang, F., Wei, K., Baglaenko, Y., Brenner, M., Loh, P.R., and Raychaudhuri, S. (2019). Fast, sensitive and accurate integration of single-cell data with Harmony. Nat Methods 16, 1289–1296. 10.1038/s41592-019-0619-0.

53. Zappia, L., and Oshlack, A. (2018). Clustering trees: a visualization for evaluating clusterings at multiple resolutions. Gigascience 7. 10.1093/gigascience/giy083.

