## Supplemental Figures for "The EBI2/CH25H Axis Regulates Mast Cell Progenitor Recruitment to Inflamed Pulmonary Tissue"

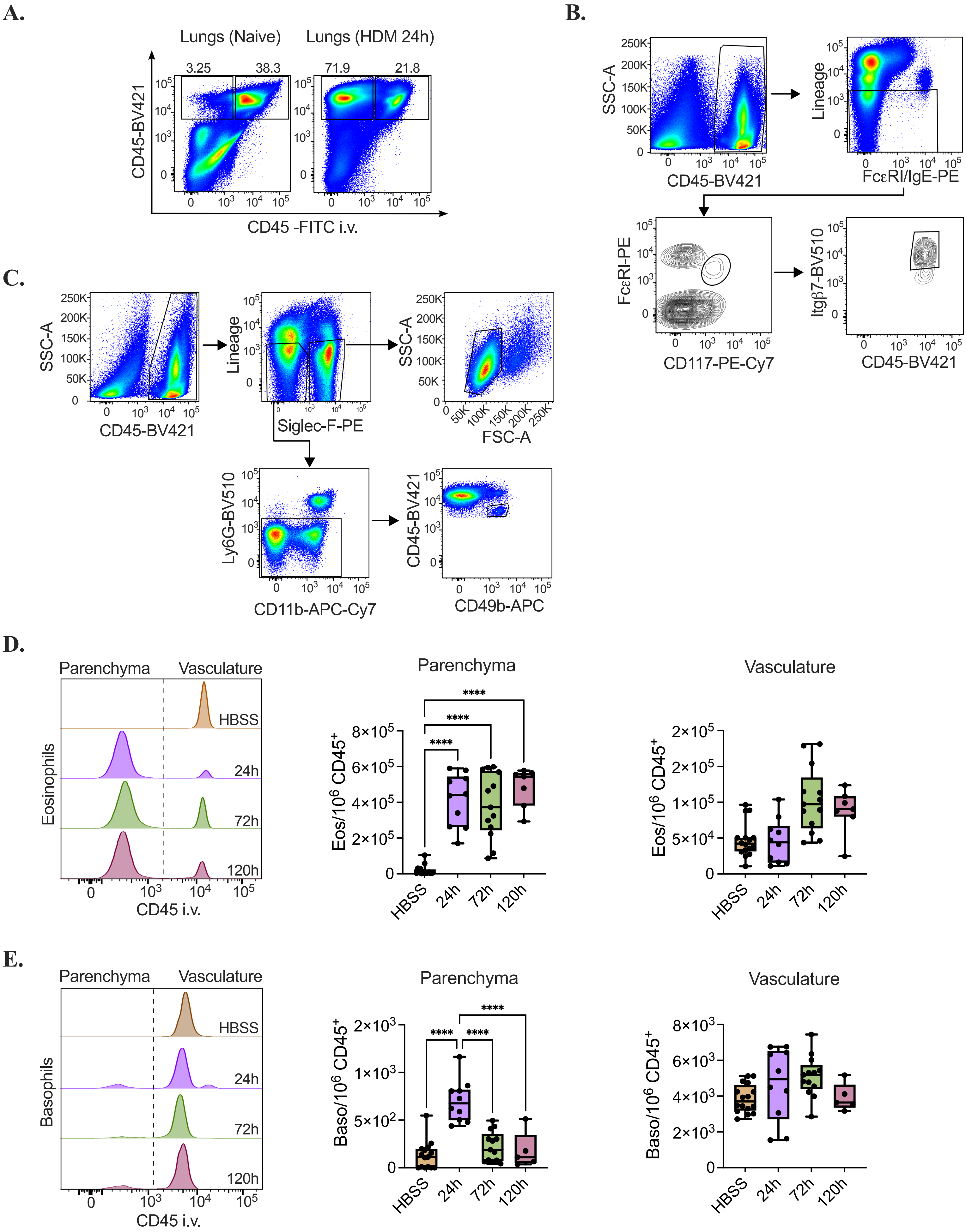

A.
Lungs (Naive)
Lungs (HDM 24h)
3.25
38.3
71.9
21.8
CD45-BV421
CD45 -FITC i.v.
$10^5$ $10^4$ $10^3$ 0
0 $10^3$ $10^4$ $10^5$
$10^5$ $10^4$ $10^3$ 0
0 $10^3$ $10^4$ $10^5$
B.
SSC-A
250K 200K 150K 100K 50K 0
0 $10^3$ $10^4$ $10^5$
CD45-BV421
Lineage
$10^5$ $10^4$ $10^3$ 0
0 $10^3$ $10^4$ $10^5$
FcεRI/IgE-PE
FcεRI-PE
$10^5$ $10^4$ $10^3$ 0
0 $10^3$ $10^4$ $10^5$
CD117-PE-Cy7
Itgβ7-BV510
$10^5$ $10^4$ $10^3$ 0
0 $10^3$ $10^4$ $10^5$
CD45-BV421
C.
SSC-A
250K 200K 150K 100K 50K 0
0 $10^3$ $10^4$ $10^5$
CD45-BV421
Lineage
$10^5$ $10^4$ $10^3$ 0
0 $10^3$ $10^4$ $10^5$
Siglec-F-PE
SSC-A
250K 200K 150K 100K 50K 0
0 50K 100K 150K 200K 250K
FSC-A
Ly6G-BV510
$10^5$ $10^4$ $10^3$ 0
0 $10^3$ $10^4$ $10^5$
CD11b-APC-Cy7
CD45-BV421
$10^5$ $10^4$ $10^3$ 0
0 $10^3$ $10^4$ $10^5$
CD49b-APC
D.
Parenchyma
Vasculature
Eosinophils
HBSS
24h
72h
120h
0 $10^3$ $10^4$ $10^5$
CD45 i.v.
Parenchyma
Eos/$10^6$ $CD45^+$
$8×10^5$ $6×10^5$ $4×10^5$ $2×10^5$ 0
****
****
****
HBSS 24h 72h 120h
Vasculature
Eos/$10^6$ $CD45^+$
$2×10^5$ $2×10^5$ $1×10^5$ $5×10^4$ 0
HBSS 24h 72h 120h
E.
Parenchyma
Vasculature
Basophils
HBSS
24h
72h
120h
0 $10^3$ $10^4$ $10^5$
CD45 i.v.
Parenchyma
Baso/$10^6$ $CD45^+$
$2×10^3$ $1×10^3$ $5×10^2$ 0
****
****
****
HBSS 24h 72h 120h
Vasculature
Baso/$10^6$ $CD45^+$
$8×10^3$ $6×10^3$ $4×10^3$ $2×10^3$ 0
HBSS 24h 72h 120h


**Figure S1**

**A.**

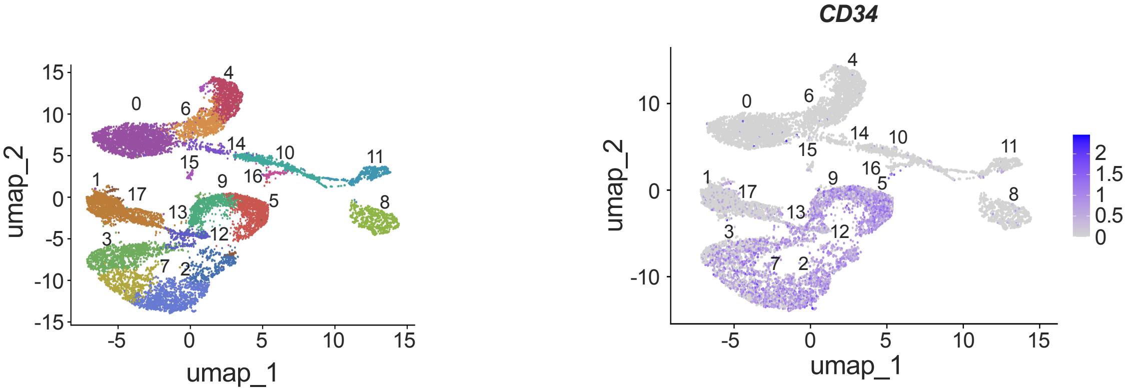


**B.**

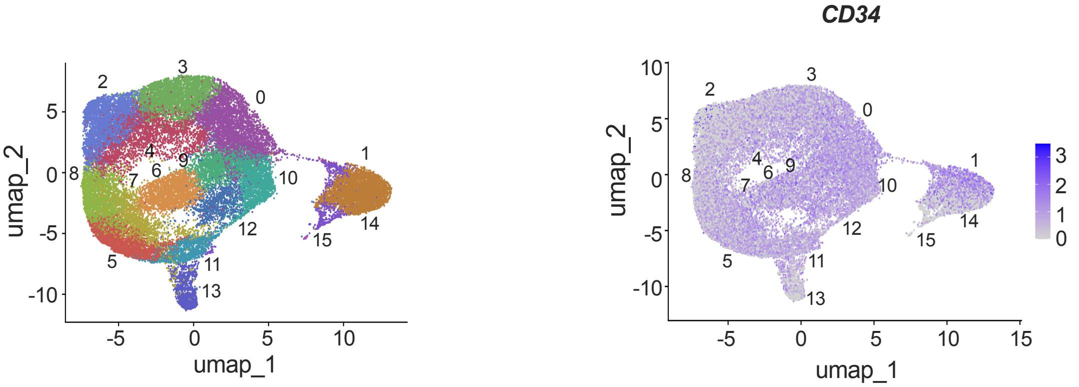


**C.**

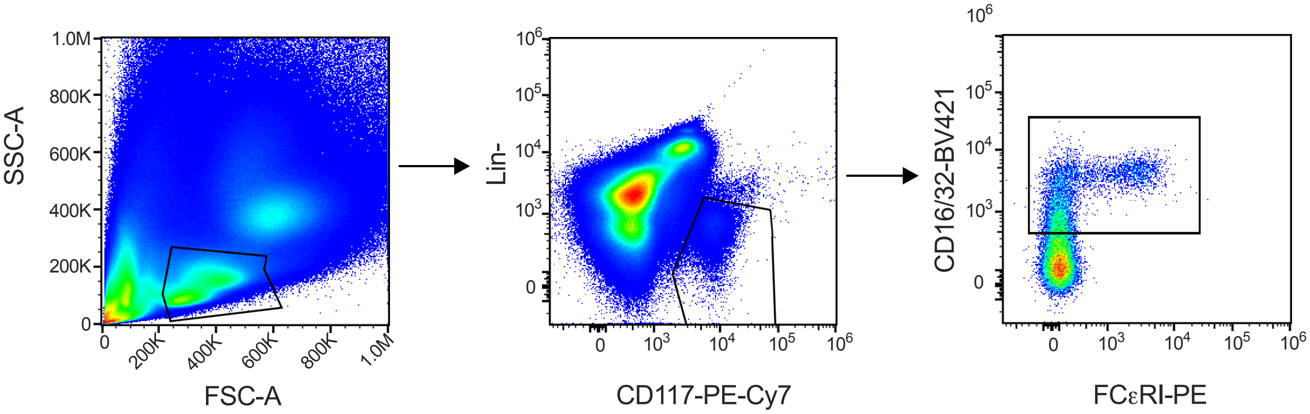


**D.**

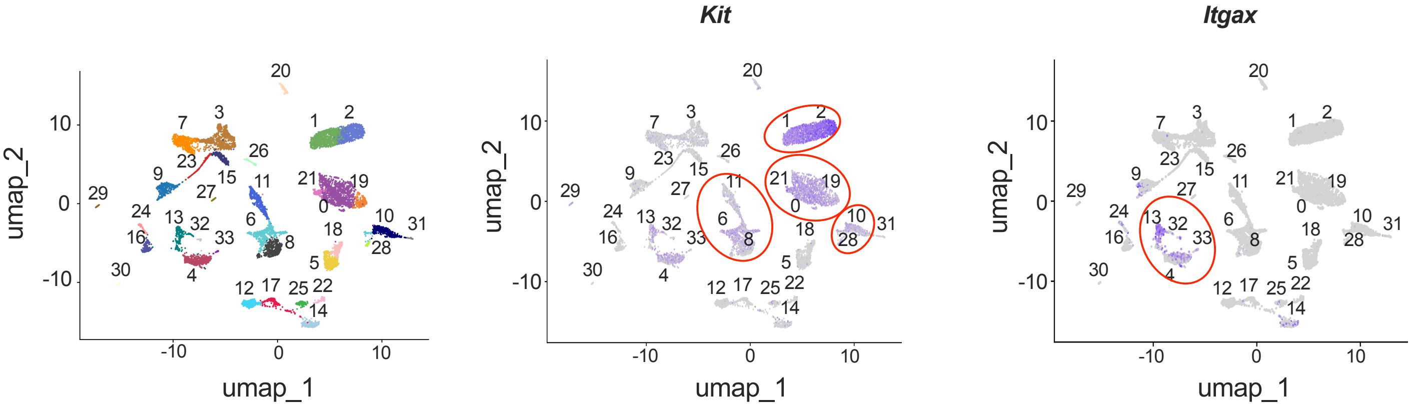


**Figure S2**

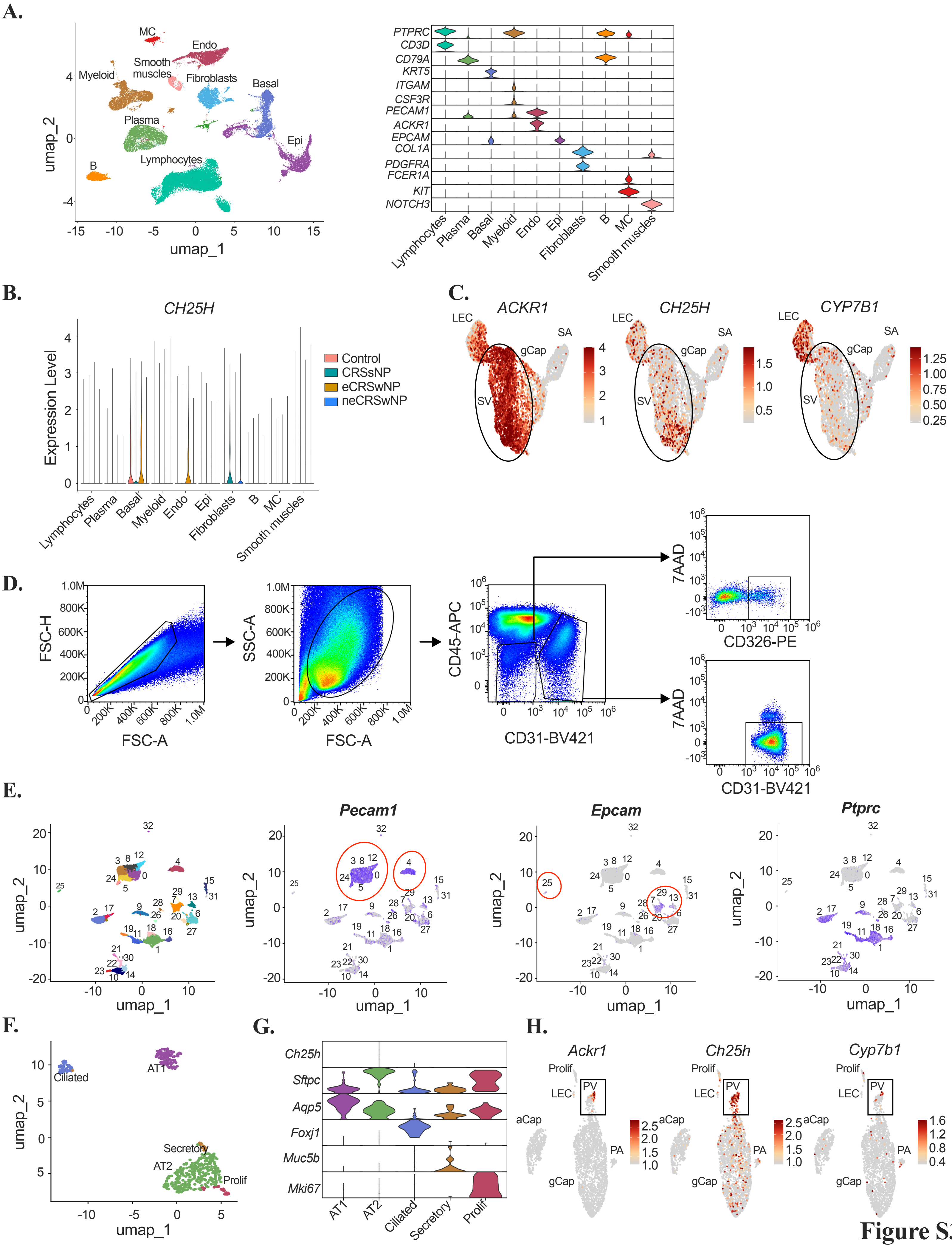

A.
umap_2
4
0
-4
-15
-10
-5
0
5
10
15
umap_1
MC
Endo
Smooth muscles
Myeloid
Fibroblasts
Basal
Plasma
Epi
Lymphocytes
B
PTPRC
CD3D
CD79A
KRT5
ITGAM
CSF3R
PECAM1
ACKR1
EPCAM
COL1A
PDGFRA
FCER1A
KIT
NOTCH3
Lymphocytes
Plasma
Basal
Myeloid
Endo
Epi
Fibroblasts
B
MC
Smooth muscles
B.
CH25H
Expression Level
4
3
2
1
0
Lymphocytes
Plasma
Basal
Myeloid
Endo
Epi
Fibroblasts
B
MC
Smooth muscles
Control
CRSsNP
eCRSwNP
neCRSwNP
C.
ACKR1
LEC
SA
gCap
SV
4
3
2
1
CH25H
LEC
SA
gCap
SV
1.5
1.0
0.5
CYP7B1
LEC
SA
gCap
SV
1.25
1.00
0.75
0.50
0.25
D.
FSC-H
1.0M
800K
600K
400K
200K
0
0
200K
400K
600K
800K
1.0M
FSC-A
SSC-A
1.0M
800K
600K
400K
200K
0
0
200K
400K
600K
800K
1.0M
FSC-A
CD45-APC
$10^6$
$10^5$
$10^4$
$10^3$
0
0
$10^3$
$10^4$
$10^5$
$10^6$
CD31-BV421
7AAD
$10^6$
$10^5$
$10^4$
$10^3$
0
$-10^3$
0
$10^3$
$10^4$
$10^5$
$10^6$
CD326-PE
7AAD
$10^6$
$10^5$
$10^4$
$10^3$
0
$-10^3$
0
$10^3$
$10^4$
$10^5$
$10^6$
CD31-BV421
E.
umap_2
20
10
0
-10
-20
-10
0
10
umap_1
32
3
8
12
4
24
0
5
25
15
31
29
7
13
28
9
2
17
26
20
6
27
19
11
18
16
1
21
30
22
23
10
14
Pecam1
umap_2
20
10
0
-10
-20
-10
0
10
umap_1
32
3
8
12
4
24
0
5
25
15
31
29
7
13
28
9
2
17
26
20
6
27
19
11
18
16
1
21
30
22
23
10
14
Epcam
umap_2
20
10
0
-10
-20
-10
0
10
umap_1
32
3
8
12
4
24
0
5
25
15
31
29
7
13
28
9
2
17
26
20
6
27
19
11
18
16
1
21
30
22
23
10
14
Ptprc
umap_2
20
10
0
-10
-20
-10
0
10
umap_1
32
3
8
12
4
24
0
5
25
15
31
29
7
13
28
9
2
17
26
20
6
27
19
11
18
16
1
21
30
22
23
10
14
F.
umap_2
10
5
0
5
-10
-5
0
5
umap_1
Ciliated
AT1
Secretory
AT2
Prolif
G.
Ch25h
Sftpc
Aqp5
Foxj1
Muc5b
Mki67
AT1
AT2
Ciliated
Secretory
Prolif
H.
Ackr1
Prolif
LEC
PV
aCap
PA
gCap
2.5
2.0
1.5
1.0
Ch25h
Prolif
LEC
PV
aCap
PA
gCap
2.5
2.0
1.5
1.0
Cyp7b1
Prolif
LEC
PV
aCap
PA
gCap
1.6
1.2
0.8
0.4


**Figure S3**

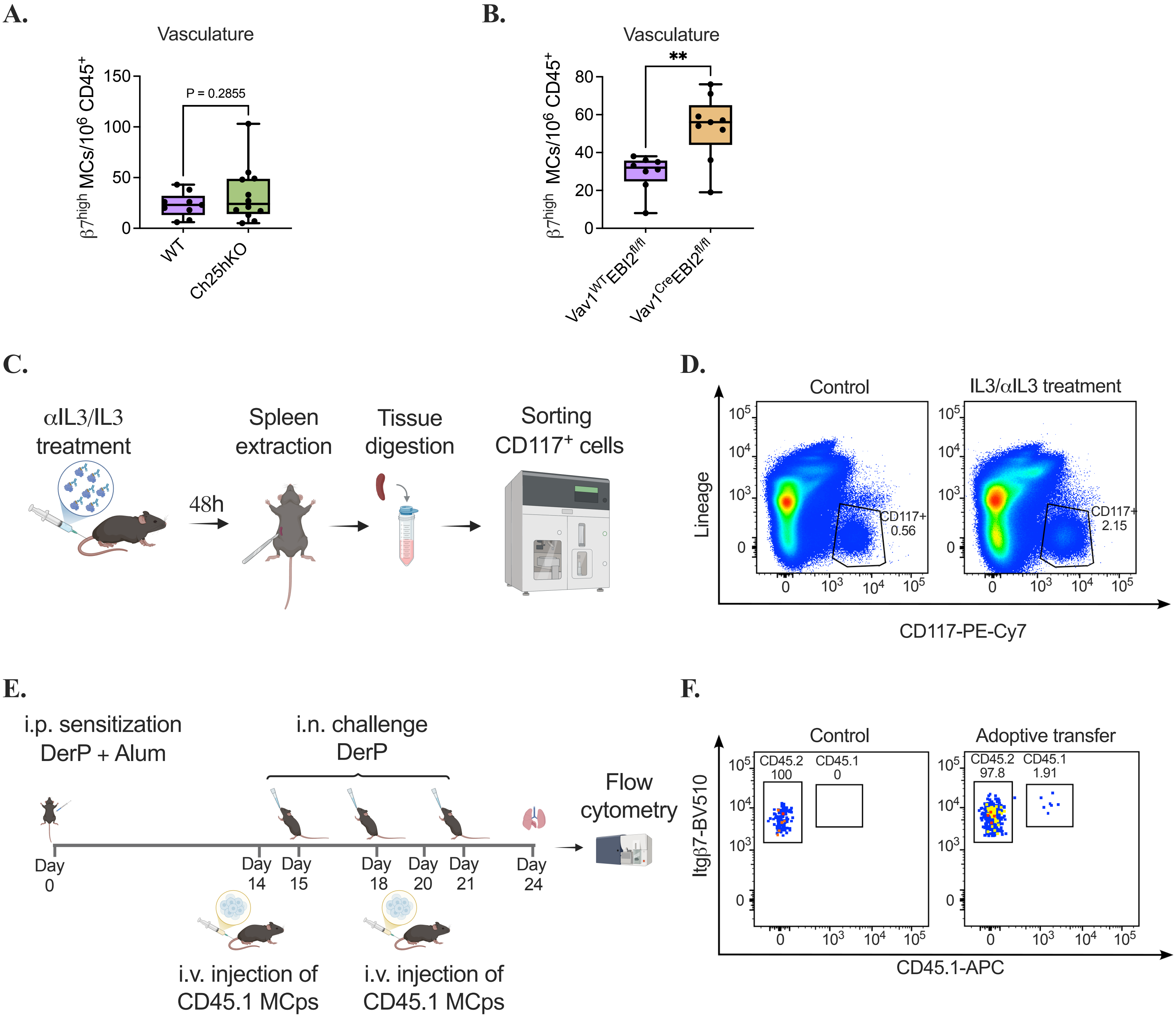

A.
Vasculature
$\beta 7^{high}$ MCs/$10^6$ $CD45^+$
150
100
50
0
P = 0.2855
WT
Ch25hKO
B.
Vasculature
$\beta 7^{high}$ MCs/$10^6$ $CD45^+$
80
60
40
20
0
**
$Vav1^{WT}EBI2^{fl/fl}$
$Vav1^{Cre}EBI2^{fl/fl}$
C.
αIL3/IL3 treatment
48h
Spleen extraction
Tissue digestion
Sorting $CD117^+$ cells
D.
Control
IL3/αIL3 treatment
Lineage
$10^5$
$10^4$
$10^3$
0
CD117+ 0.56
0
$10^3$
$10^4$
$10^5$
$10^5$
$10^4$
$10^3$
0
CD117+ 2.15
0
$10^3$
$10^4$
$10^5$
CD117-PE-Cy7
E.
i.p. sensitization DerP + Alum
i.n. challenge DerP
Day 0
Day 14
Day 15
Day 18
Day 20
Day 21
Day 24
Flow cytometry
i.v. injection of CD45.1 MCps
i.v. injection of CD45.1 MCps
F.
Control
Adoptive transfer
Itgβ7-BV510
$10^5$
$10^4$
$10^3$
0
CD45.2 100
CD45.1 0
0
$10^3$
$10^4$
$10^5$
$10^5$
$10^4$
$10^3$
0
CD45.2 97.8
CD45.1 1.91
0
$10^3$
$10^4$
$10^5$
CD45.1-APC


**Figure S4**

### Supplementary Figure legends:

**Figure S1: (A)** Identification of vascular (FITC-$CD45^+$) and parenchymal (FITC-$CD45^-$) leukocytes in the lung in naïve or DerP-challenged mice sacrificed three minutes following i.v. injection of FITC-conjugated anti-CD45 antibody by flow cytometry. **(B)** Gating strategy for identifying $Itg\beta7^{high}$ MCs within the lung following DerP challenge. Arrows indicate sequential gates. **(C)** Gating strategy for identifying eosinophils ($Lin^-SiglecF^+SSC^{high}$) and basophils ($Lin^-SiglecF^-Ly6G^-CD49b^+CD45^{Low}$) within the lung following DerP challenge. Arrows indicate sequential gates. (**D-E**) Analysis of **(D)** eosinophils and **(E)** basophils localization within the lung following DerP challenge. Representative histograms showing i.v. anti-CD45 binding at indicated timepoints (left), with quantitative analysis of each cell type as a proportion of CD45+ cell in the parenchyma (middle) and vasculature (right) for HBSS-challenged mice and at 24, 72 and 120h following the third DerP challenge (n=5-16 mice/group). (Tukey’s Multiple Comparisons test).

**Figure S2:** UMAP plot showing re-analysis of human peripheral blood progenitor populations from **(A)** Wu, C et al.[1] and **(B)** Quaranta, P et al.[2] (left) with UMAP plot depicting *CD34* expression across each cluster (right). **(C)** Gating strategy for sorting murine $CD117^+CD16/32^+$ progenitors from the spleens of naïve mice. **(D)** UMAP plot showing mouse splenic $CD117^+CD16/32^+$ clusters (left) and indicating Kit (Middle) and Itgax (right) expression, marked by red circles, across all clusters.

**Figure S3: (A)** UMAP plot showing re-analysis of Wang, et al.[3] scRNA-seq dataset encompassing sinonasal tissue from healthy donors and patients with three disease endotypes (Left), with violin plots indicating canonical markers used for cell cluster identification (Right). **(B)** Violin plot displaying the *CH25H* transcript levels in each cluster stratified by disease endotype. **(C)** Feature Plot showing expression of the vascular endothelial marker *ACKR1* relative to *CH25H* in human sinonasal endothelial cells. **(D)** Schematic representation of the gating strategy used to sort $CD326^+$ epithelial cells and $CD31^+$ endothelial cells from the lungs of control and DerP-challenged mice.

**(E)** UMAP plot showing mouse lung clusters (left), with $Ptprc^{-}Pecam1^{+}$ and $Ptprc^{-}Epcam^{+}$ clusters marked by red circles (right). **(F)** UMAP display lung epithelial cells from HBSS and HDM-challenged mice. **(G)** Violin plots displaying *Ch25* and cluster-defining transcripts in lung epithelial clusters. **(H)** Feature Plot representation of Ackr1 and Ch25h expression in mouse endothelial cells.

**Figure S4: (A)** Quantification of vascular ($FITC^{+}$) $\beta7^{high}$ MCs as a proportion of total vascular $CD45^{+}$ cells in WT (n=9) and Ch25hKO mice (n=12) 24h after the final DerP challenge. **(B)** Quantification of vascular ($FITC^{+}$) $\beta7^{high}$ MCs as a proportion of total vascular in $Vav1^{wt}EBI2^{fl/fl}$ (n=8) and $Vav1^{Cre}EBI2^{fl/fl}$ mice (n=9) 24h after the final DerP challenge. **$p<0.01$ (Welch’s t-test). **(C)** Schematic protocol for expanding splenic $Kit^{+}$ progenitors through injection of IL-3/anti-IL-3 immune complexes. **(D)** Representative plot showing splenic concentration of $Lineage^{-}CD117^{+}$ cells in control mice versus vs 48h following IL-3/anti-IL-3 antibody treatment. **(E)** Schematic protocol showing approach for adoptive transfer of expanded splenic $Lin^{-}CD45.1^{+}CD117^{+}$ cells into $CD45.2^{+}$ $Vav1^{Cre}EBI2^{fl/fl}$ mice during T2I. **(F)** Representative plot showing $CD45.1^{+}\beta7high$ MCs within the lungs of $Vav1^{Cre}EBI2^{fl/fl}$ mice at baseline or following adoptive transfer of WT $CD45.1^{+}$ $Kit^{+}$ progenitors

#### References:


1. Wu, C., Boey, D., Bril, O., Grootens, J., Vijayabaskar, M.S., Sorini, C., Ekoff, M., Wilson, N.K., Ungerstedt, J.S., Nilsson, G., and Dahlin, J.S. (2022). Single-cell transcriptomics reveals the identity and regulators of human mast cell progenitors. Blood Adv *6*, 4439-4449. 10.1182/bloodadvances.2022006969.
2. Quaranta, P., Basso-Ricci, L., Jofra Hernandez, R., Pacini, G., Naldini, M.M., Barcella, M., Seffin, L., Pais, G., Spinozzi, G., Benedicenti, F., et al. (2024). Circulating hematopoietic stem/progenitor cell subsets contribute to human hematopoietic homeostasis. Blood *143*, 1937-1952. 10.1182/blood.2023022666.
3. Wang, W., Xu, Y., Wang, L., Zhu, Z., Aodeng, S., Chen, H., Cai, M., Huang, Z., Han, J., Wang, L., et al. (2022). Single-cell profiling identifies mechanisms of inflammatory

heterogeneity in chronic rhinosinusitis. Nat Immunol *23*, 1484-1494. 10.1038/s41590-022-01312-0.
